# Maize and sorghum transcriptomes reveal viral diversity and candidate vectors for genome editing

**DOI:** 10.64898/2026.12.21.775829

**Authors:** Jacob R. Botkin, Ronan Keener, Erik A. Myers, Ji Hyun Kim, Charles E. Anderson, Nick Klejeski, Abraham R. Steinberger, Sara Endejan, Robert Alvarez-Quinto, Daniel F. Voytas

## Abstract

Plant RNA viruses can deliver genome-editing reagents without DNA integration or the need for tissue culture, but no vector that reaches the germline has been established for maize or sorghum. Here, we analyze 19,758 publicly available maize and sorghum transcriptomes from 29 countries to characterize their viromes and prioritize viral vector candidates. We detect 153 known plant-associated virus species in maize and 44 in sorghum, with 23 species shared between the two crops. We also identify 333 uncharacterized viral sequences assigned to orders containing plant-associated viruses, including 33 near-complete viral genomes. Because tissue tropism can constrain germline access, we analyze viral occurrence by tissue and sequence 31 RNA samples from seedlings grown from surface-sterilized seeds, identifying viruses whose presence is consistent with vertical transmission. Together these analyses nominate 11 candidate vectors. From a public maize embryo transcriptome, we reconstruct a sugarcane mosaic virus genome and build an infectious clone that establishes systemic infection and expresses a fluorescent reporter in maize. Public sequence data thus yield not only viral diversity but also candidate reagents for genetic improvement of cereals.

## Introduction

Maize (*Zea mays* L.) and sorghum (*Sorghum bicolor* L.) are closely related C4 cereals of the *Andropogoneae* tribe of the *Poaceae*^1,2^. Together, they supply more than 1.2 billion metric tons of grain annually for food, feed, fuel, and fodder^3^. Both species are susceptible to numerous viral pathogens that cause substantial yield losses^4,5^. More than 50 maize-infecting viruses have been reported across the *Potyviridae*, *Secoviridae*, *Tombusviridae*, *Geminiviridae*, *Reoviridae*, and *Rhabdoviridae*^6,7^, and at least 23 viruses infect sorghum, with viral diseases reported across Asia and Africa^8^. Several economically important viruses infect both crops, including sugarcane mosaic virus (SCMV), sorghum mosaic virus (SrMV), maize dwarf mosaic virus (MDMV), maize chlorotic mottle virus (MCMV), maize chlorotic dwarf virus (MCDV), and maize mosaic virus (MMV)^9–12^. Co-infection by MCMV and a potyvirus, such as SCMV, causes maize lethal necrosis (MLN), resulting in severe yield losses in sub-Saharan Africa^13^. Despite this burden, viral diversity associated with maize and sorghum has not been surveyed at scale, limiting both surveillance and virus-based biotechnology to a narrow and geographically skewed set of viral isolates^14^.

Deploying genome editing in maize and sorghum is constrained by reagent delivery. Conventional editing requires stable transformation and regeneration through tissue culture, which is slow, genotype restricted, and unavailable for most elite and locally adapted germplasm. Plant RNA viruses offer an attractive alternative: they move editing reagents systemically through an intact plant without DNA integration or tissue culture, and if they reach cells that contribute to the germline, the resulting edits are heritable. Heritable virus-induced gene editing (VIGE) has been achieved in solanaceous dicots, using tobacco rattle virus (TRV) to deliver single guide RNAs (sgRNAs) to Cas9-expressing *Nicotiana benthamiana* and tomato^15,16^. In monocots, barley stripe mosaic virus (BSMV) creates heritable edits in Cas9-expressing lines of barley and wheat^17,18^. Foxtail mosaic virus (FoMV), potato virus X (PVX), tobacco ringspot virus (TRSV), and members of the *Potyviridae* have also been developed as virus-induced genome editing (VIGE) vectors, with heritability varying by virus and host^19–22^. Barley yellow striate mosaic virus (BYSMV), a negative-strand rhabdovirus, delivered both Cas9 and a sgRNA to wheat, although its requirement for a planthopper intermediate limits general use^23^. No vector capable of reaching germline tissue and generating heritable edits has been established for maize and sorghum.

Identifying a viral vector that accesses the germline may require interrogating viral diversity at a depth not provided by field sampling. Virome studies in row crops have generally analyzed small numbers of field-collected samples, often symptomatic leaf tissue, and they recovered comparatively few known and novel species^24–26^. Public repositories, by contrast, now hold millions of high-throughput sequencing libraries spanning many genotypes, geographies and tissues^27^. Metagenomic mining of such data has uncovered extensive viral diversity in terrestrial and aquatic ecosystems^28–31^, and has identified viral pathogens of horticultural crops such as apple, blackberry, raspberry, citrus, and grape^32^. Analysis of more than 17,000 rice transcriptomes recovered 276 known viruses and 534 novel viral sequences, some with tissue-specific distributions^33^. Tissue resolution makes this data useful for vector discovery, because plant viruses can differ in tropism^34,35^ and only those reaching reproductive or meristematic tissue are plausible routes to heritable editing. Viral vector candidates derived from public repositories carry one important caveat: sequences may originate from associated fungi, bacteria, insects, or other types of contamination. Metagenomic identification therefore nominates candidates but cannot establish plant infectivity, which requires experimental validation^36^.

Here we analyze 19,758 publicly available maize and sorghum transcriptomes from 29 countries to characterize viral diversity and to prioritize candidate VIGE vectors. We reasoned that viruses detected in reproductive and meristematic tissues, including seed, embryo, and shoot apical meristem (SAM), would be the most likely to access the germline. Using a bioinformatic pipeline modified from Zhu et al., 2025 (Supplementary Fig. 1), we classify known and uncharacterized viruses, resolve their geographic and tissue distributions, and annotate near-complete genomes of uncharacterized viruses by protein domain composition and phylogeny. We then sequence 31 RNA samples from plants grown from surface-sterilized maize and sorghum seed to identify viruses consistent with vertical transmission. Finally, we test our overarching premise by reconstructing an infectious SCMV clone entirely from public RNA sequence data from maize embryo tissue and show systemic infection and reporter expression in maize.

## Results

### Known and uncharacterized viruses identified in maize and sorghum transcriptomes

We analyzed 19,758 maize and sorghum transcriptomes from 29 countries, selected for the availability of tissue-type metadata (Fig. 1a-c, Supplementary Table 1). The datasets comprised 13,686 maize and 6,072 sorghum libraries, primarily from cultivated *Zea mays* and *Sorghum bicolor*, with additional representation of subspecies and wild relatives. Maize datasets spanned a broader range of tissues than sorghum datasets, which were mostly derived from leaves. Maize data originated predominantly from China and sorghum data from the United States. For maize, 13,686 datasets from the Sequence Read Archive (SRA) comprising 219.13 billion RNA-seq reads (30.41 trillion bp) were assembled into 702,138,059 contigs (694.06 Gb), ranging from 200 to 17,885 bp in length (contig N50=1385 bp). Homology-based screening identified 6,221 known viral contigs, including representatives of 24 families containing plant-associated members (Fig. 1d-e). Of the 3,948 contigs that aligned to viral genome records, 2,331 covered ≥90% of the reference genome, 352 covered 80-90%, and 1,265 contigs were fragmented (Fig. 1f, Supplementary Table 2). The contigs represented 545 known virus species, including 153 plant-associated species (Fig. 1h, Supplementary Table 3); non-plant-associated viruses were predominantly bacteriophages (Supplementary Figs. 2, 3). SCMV was the most frequently detected plant-associated virus, followed by maize yellow mosaic virus (MaYMV), MCMV, MDMV, bermuda grass southern mosaic virus (BgSMV), and MATV (Supplementary Table 4).

**Fig. 1.**
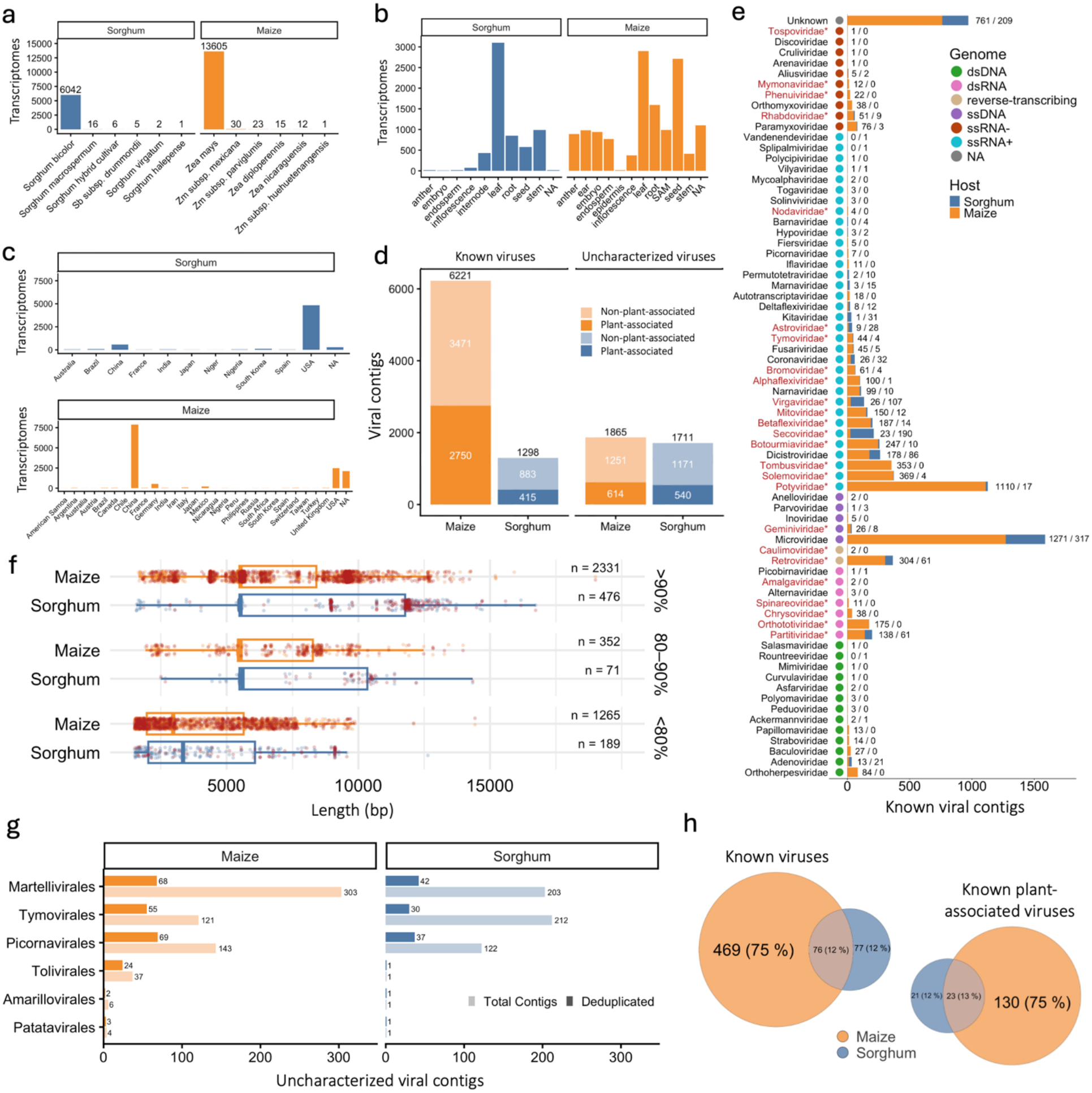
Classification of known and uncharacterized viral diversity identified in maize and sorghum transcriptomes. The number of transcriptomes analyzed per (**a**) host species, (**b**) tissue type, and (**c**) geographic location. (**d**) The number of viral contigs classified as known or uncharacterized. Known viral contigs were further classified according to whether they belonged to families containing plant-associated viruses. Uncharacterized viral contigs were classified according to whether they belonged to orders with plant-associated viruses based on RdRP homology. Viral contigs were classified as known if they shared ≥75% nucleotide identity over ≥50% query length with a viral sequence in NCBI. (**e**) Family classification and genome characteristics for known viral contigs. Red font and asterisks denote families containing plant-associated viruses. Numbers at the ends of bars indicate total viral contig counts per family (maize / sorghum). (**f**) Estimated numbers of complete (≥90% of viral genome length), near-complete (80-90%), and fragmented (≤80%) viral genomes based on alignments of known viral contigs to complete viral genome records. Plant-associated viral species are shown in red, whereas non-plant-associated species are shown in orange for maize and blue for sorghum. (**g**) Uncharacterized viral contigs assigned to orders containing plant-associated viruses based on RdRP homology. Deduplicated counts are shown in dark orange for maize and dark blue for sorghum. (H) The number of unique known virus species (left), and unique known plant-associated virus species (right) identified in maize and sorghum transcriptomes.

To identify more divergent viral sequences, we used Hidden Markov Models (HMMs) to detect conserved motifs in RNA-dependent RNA polymerases (RdRPs). This analysis identified 1,865 uncharacterized maize viral contigs spanning 23 predicted orders, including 614 assigned to orders containing plant-associated viruses (Fig. 1d, Supplementary Table 5). After deduplication, the latter represented 221 uncharacterized viral sequences, primarily from the *Martellivirales*, *Tolivirales*, *Tymovirales*, *Patatavirales*, *Amarillovirales*, and *Picornavirales* (Fig. 1g). Contig sequences are provided in Supplementary Table 6.

For sorghum 6,072 SRA datasets comprising 146.7 billion RNA-seq reads (21.23 trillion bp) were assembled into 231,904,533 contigs (234.44 Gb), ranging from 200 to 13,107 bp in length (contig N50=1305 bp). Homology-based screening identified 1,298 known viral contigs, including 415 from 15 families containing plant-associated species (Fig. 1d-e). The identified viruses encompassed a range of genome types, including positive- and negative-sense ssRNA, dsRNA, dsDNA, ssDNA, and reverse-transcribing genomes, with *Microviridae* and *Potyviridae* the most highly represented families overall (Fig. 1e). Of the known viral contigs, 476 covered ≥90% of the reference genome, 71 covered 80-90%, and 189 contigs were fragmented (Fig. 1f). These contigs represented 153 known virus species, including 44 plant-associated species, 23 of which were also detected in maize (Fig. 1h, Supplementary Table 3). MCDV, sorghum chlorotic spot virus (SCSV), alloteropsis cryptic virus 2 (ACV2), rice curl dwarf-associated virus (RCDaV), and morogoro maize-associated virus (MMaV) were most frequently detected. Maize-associated picornavirus (MaPV) and maize-associated retrovirus 1 were found at similar frequencies in maize and sorghum (Supplementary Table 4).

HMM-based screening of sorghum assemblies identified 1,711 uncharacterized viral contigs spanning 19 predicted orders, including 540 assigned to orders containing plant-associated viruses (Fig. 1d, Supplementary Table 5). After deduplication, the latter represented 112 uncharacterized viral sequences from orders with plant-associated viruses (Fig. 1g). Together, the homology- and HMM-based analyses revealed substantial known and previously uncharacterized viral diversity associated with sorghum, including viruses shared with maize.

### Virus detection varies across geographic regions and tissue types

The representation of known plant-associated virus families varied among geographic regions (Fig. 2). Most virus-containing maize transcriptomes originated from China (n=3,435), the United States (n=979), and Mexico (n=777). In China, the most frequently detected virus families were *Potyviridae* (853 contigs), *Solemoviridae* (280 contigs), and *Betaflexiviridae* (175 contigs), whereas the *Botourmiaviridae* (133 contigs) were prevalent in datasets from the United States. Maize datasets from Mexico contained numerous *Tombusviridae* (172 contigs) and *Orthototiviridae* (132 contigs), whereas European datasets included *Potyviridae* (85 contigs) in Italy, as well as the *Partitiviridae* and *Rhabdoviridae* in Germany (Fig. 2a).

**Fig. 2.**
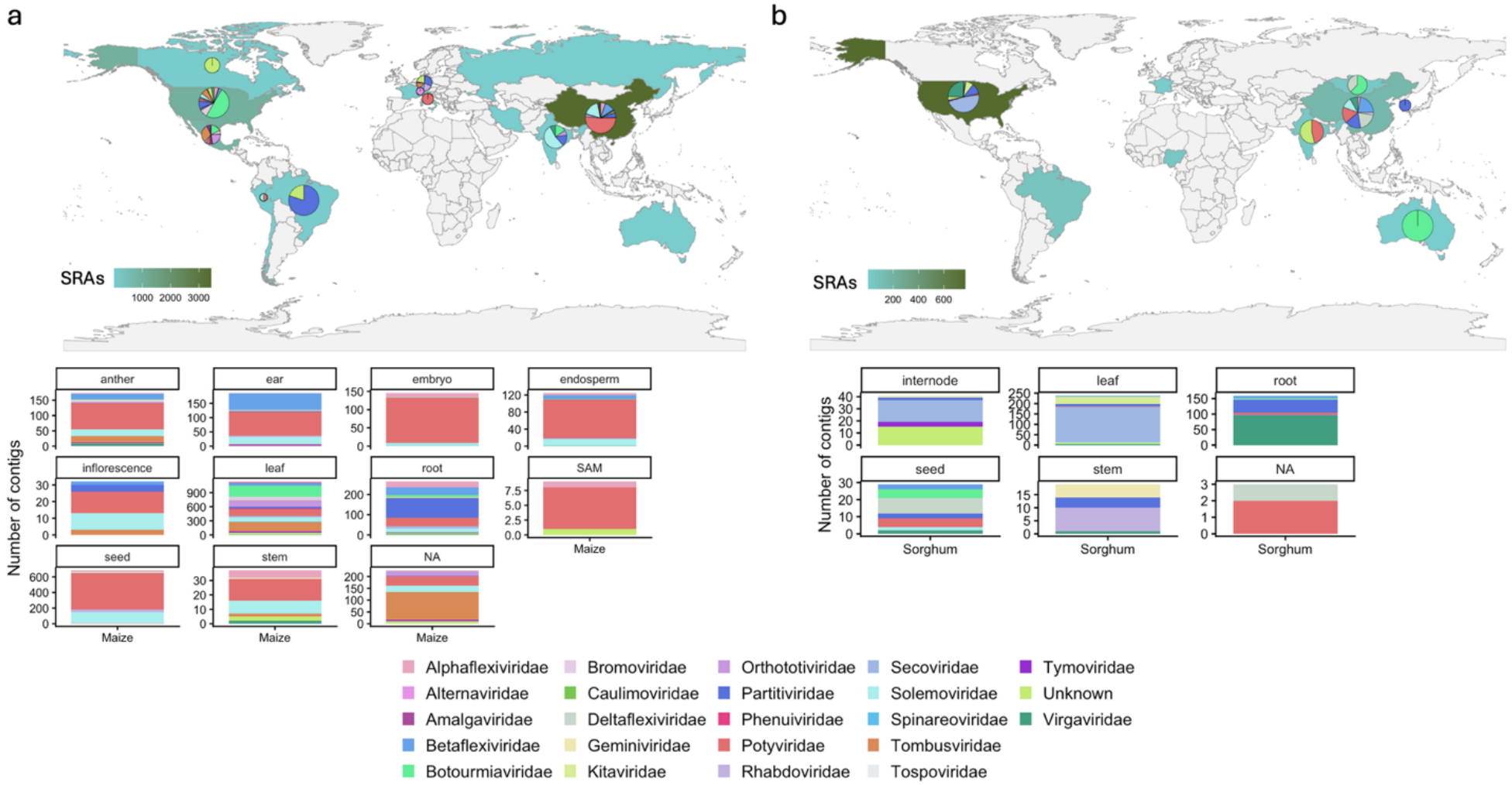
Geographic and tissue distributions of known viruses from plant-associated families. Geographic and tissue distributions of known viruses identified in (**a**) maize and (**b**) sorghum transcriptomes. World maps (top) show the geographical distribution of virus-containing transcriptomes. Countries are shaded from teal to dark green according to the number of SRA datasets containing known viruses from plant-associated families. Pie charts illustrate the relative representation of virus families among known viral contigs identified within each country. Pie chart diameters have been enlarged in some cases to make colors visible; total numbers of known viral contigs within each virus family is shown in Fig. 1e. Tissue distributions (bottom) show the numbers of known viral contigs from plant-associated families detected in each host tissue type.

Virus detection also varied among maize tissue types. Leaf transcriptomes contained the greatest diversity of viral families, including *Botourmiaviridae* (234 contigs), *Tombusviridae* (201 contigs), *Potyviridae* (144 contigs), and *Orthototiviridae* (142 contigs), whereas root transcriptomes contained *Partitiviridae* (98 contigs) and *Betaflexiviridae* (38 contigs) (Fig. 2a). In reproductive tissues, *Potyviridae* accounted for the majority of known viral contigs detected in seed (465 contigs), embryo (124 contigs), endosperm (92 contigs), ear (85 contigs), and anthers (84 contigs); *Solemoviridae* were also frequently detected in seed (143 contigs). *Rhabdoviridae*, *Alphaflexiviridae*, *Geminiviridae*, and *Tombusviridae* were detected at lower frequencies in maize seed datasets (Fig. 2a).

Analysis of sorghum transcriptomes similarly revealed differences across geographies (Fig. 2b). Most virus-containing sorghum transcriptomes originated from the United States (n=768), China (n=157), and Brazil (n=68). In the United States, the most frequently detected virus families included *Secoviridae* (190 contigs), *Virgaviridae* (99 contigs), and *Partitiviridae* (45 contigs). *Betaflexiviridae* and *Deltaflexiviridae* were detected in datasets from China, whereas *Partitiviridae* were detected in datasets from South Korea.

Virus detection varied among sorghum tissue types, with *Partitiviridae* detected across all tissue types examined (Fig. 2b). Leaf transcriptomes contained the greatest number of viral contigs, with *Secoviridae* being particularly abundant (170 contigs); root transcriptomes contained *Virgaviridae* (96 contigs) and *Partitiviridae* (42 contigs). Sorghum seed transcriptomes contained a broader range of virus families, including *Deltaflexiviridae*, *Botourmiaviridae*, *Potyviridae*, and *Partitiviridae,* although the overall number of viral contigs was lower (Fig. 2b). Because the number and distribution of transcriptomes varied substantially among countries and tissue types, these patterns should not be interpreted as estimates of the underlying composition or prevalence of virus communities.

### Tissue-specific analysis identifies viruses associated with reproductive and meristematic tissues

Next, we used tissue-specific transcriptome data to identify viruses associated with the seed, embryo, and SAM tissues, which are of particular interest because viral access to these tissues could facilitate germline transmission and applications such as VIGE (Fig. 3). BioProjects are individual NCBI submissions that contain multiple sequence datasets from different samples, tissues, or biological replicates, grouped under a single research project. In general, sequence data within a BioProject represent samples derived from the same species and collected from the same location. In maize, SCMV was detected in target tissues across 80/136 BioProjects, MaYMV across 24/67 BioProjects, and MDMV across 7/13 BioProjects (Fig. 3a). Notably, *Cytorhabdovirus hordei*, also known as BYSMV, which has previously been used for VIGE in wheat, was detected in target tissues in 4/4 BioProjects in which it was identified. In sorghum, five known viruses were detected in target tissues, including solanum melongena bistro-like virus and ACV2 in seed samples. By contrast, the two most abundant viruses identified in sorghum, MCDV and SCSV, were detected in leaf and root samples, respectively (Fig. 3b). However, some public SRA datasets derive from experiments that sampled only one tissue, such as root, so viruses that move systemically may be absent from other tissues of the same plants simply because those tissues were not sequenced. BgSMV was the only known virus detected in target tissues of both maize and sorghum and was present in target tissues in 12/16 BioProjects (Fig. 3a). Together, these results identify several viruses associated with reproductive or meristematic tissues and provide a subset of candidates for further evaluation of germline access and potential use as VIGE vectors.

**Fig. 3.**
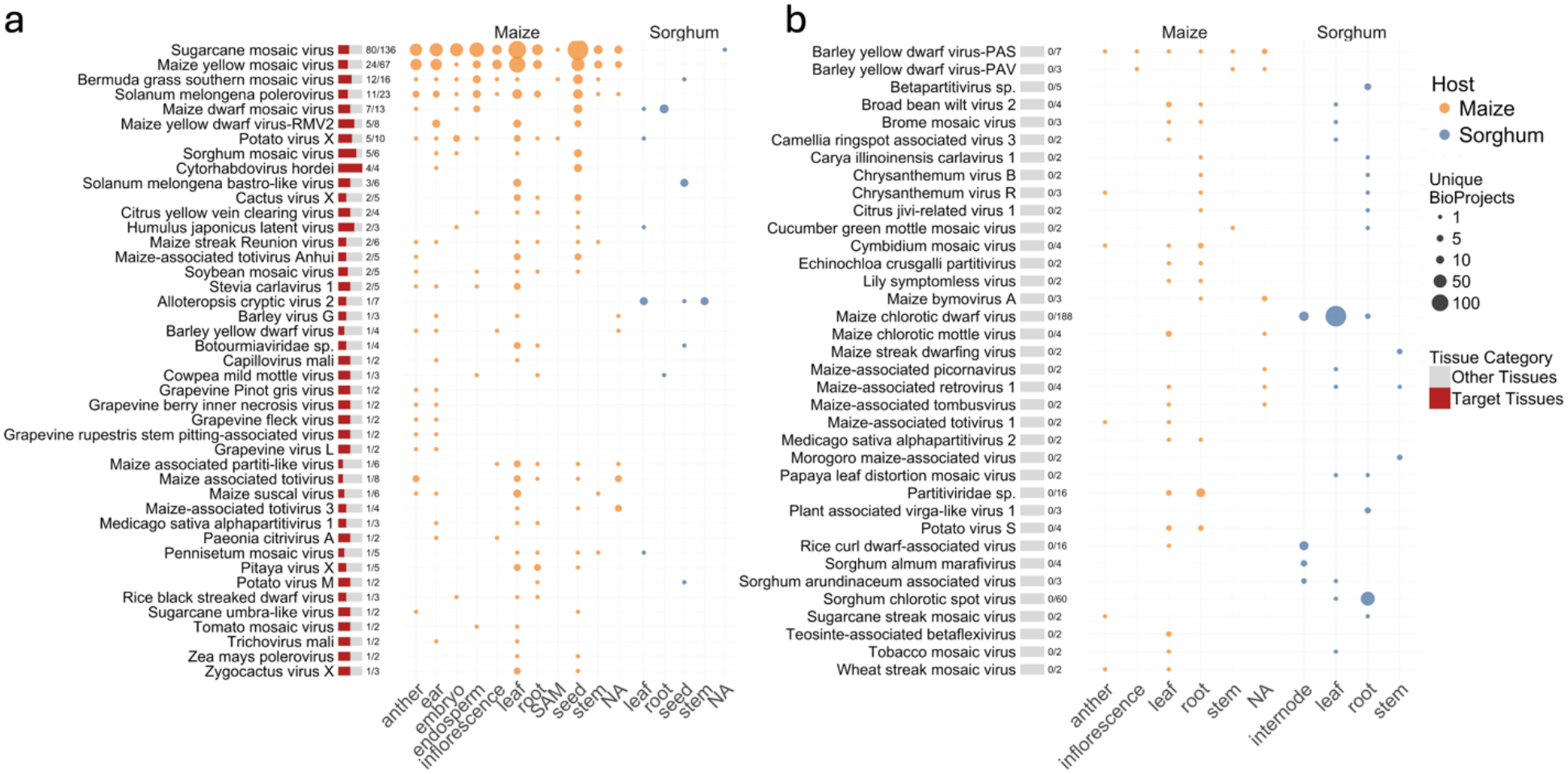
Tissue distribution of known viruses identified in maize and sorghum. Virus occurrence is summarized by the number of unique BioProjects in which each virus was detected. (**a**) Viruses detected in target tissues (seed, embryo, or SAM). Detection in these tissues identifies viruses of interest for further evaluation of germline access and potential for use as VIGE vectors. Fractions and adjacent bars indicate the number of BioProjects in which a virus was detected in target tissues relative to the total number of BioProjects in which that virus was detected across all tissues. (**b**) Known viruses detected in maize or sorghum transcriptomes but not present in target tissues (seed, embryo, or SAM).

### Uncharacterized RNA viruses found in maize and sorghum public transcriptomes

Our analysis identified 221 and 112 unique uncharacterized viral sequences associated with maize and sorghum, respectively, that were assigned to orders based on RdRP homology (Fig. 1g). These sequences were distributed primarily among the *Martellivirales*, *Tymovirales*, *Picornavirales*, *Tolivirales*, *Amarillovirales*, and *Patatavirales*. Uncharacterized viruses with near-complete genomes were placed into putative families based on phylogenetic analysis of annotated RdRP sequences (Supplementary Fig. 4-11), as well as contig size, gene order, and protein domains present (Figs. 4 and 5, Supplementary Table 7). This analysis identified 24 near-complete uncharacterized viral genomes in maize and 9 in sorghum.

**Fig. 4.**
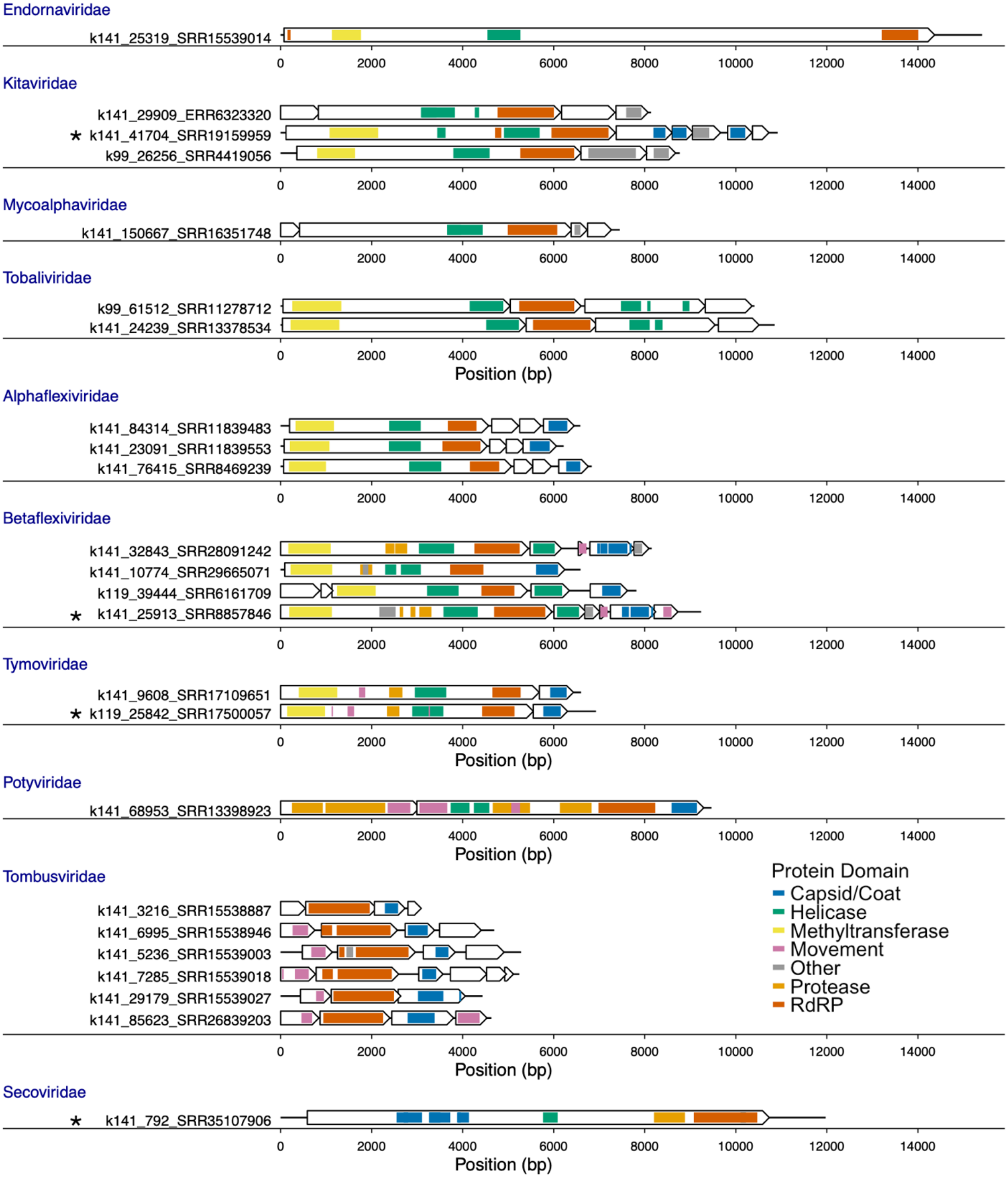
Near-complete genomes of uncharacterized viruses identified in maize transcriptomes. Viral genomes are grouped according to putative family assignments based on RdRP phylogeny, genome size and organization, and predicted protein domains (Supplementary Figs. 4-11; Supplementary Table 7). Each genome is labeled with the contig ID and SRA accession from which it was assembled. Lines represent untranslated RNA, arrows indicate predicted ORFs and their direction of translation, and colored boxes indicate predicted protein domains. Asterisks indicate viral genomes recovered from reproductive-related tissues (embryo, ear, or seed).

**Fig. 5.**
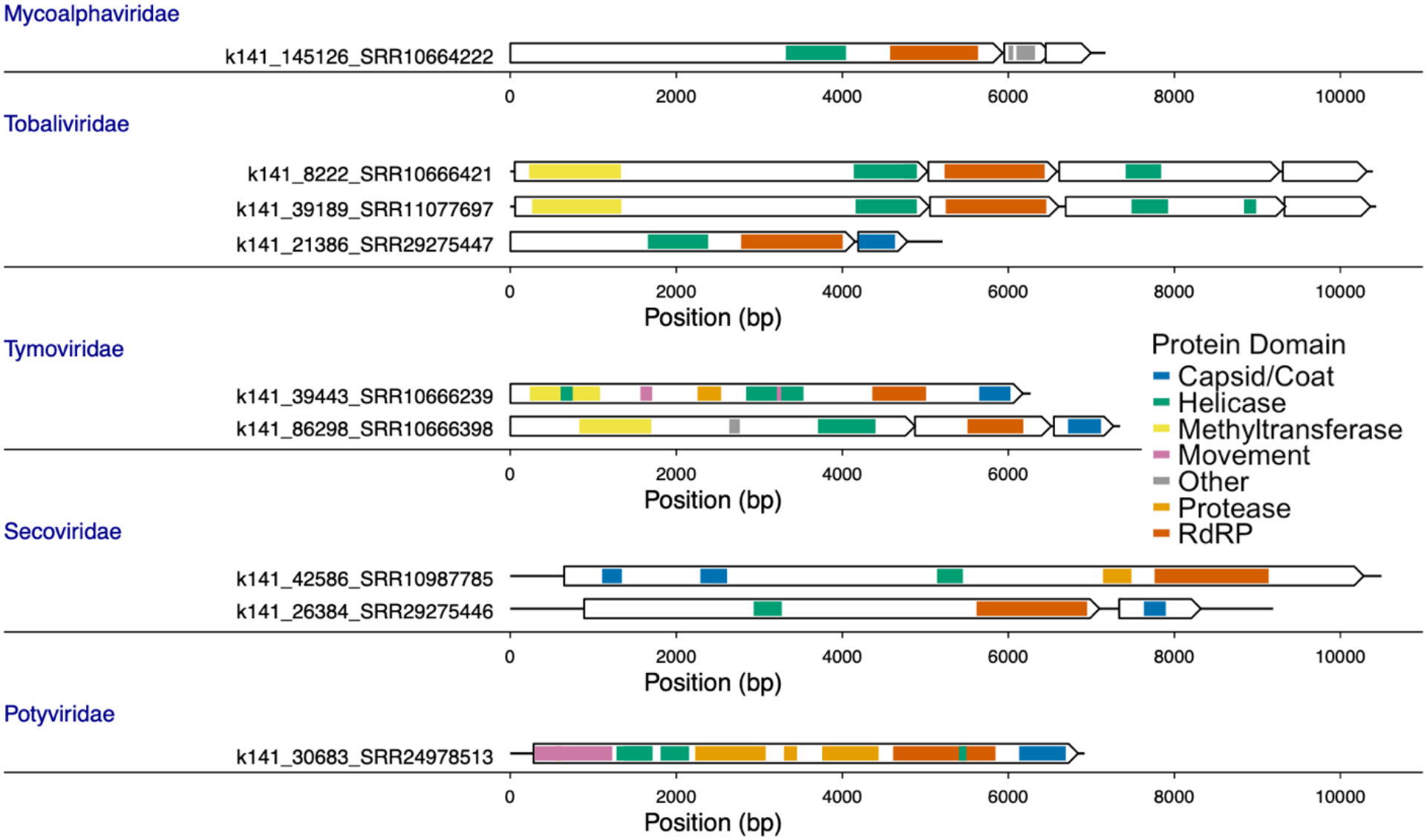
Near-complete genomes of uncharacterized viruses identified in sorghum transcriptomes. Viral genomes are grouped according to putative family assignments based on RdRP phylogeny, genome size and organization, and predicted protein domains (Supplementary Figs. 4-11; Supplementary Table 7). Each genome is labeled with the contig ID and SRA accession from which it was assembled. Lines represent untranslated RNA, arrows indicate predicted ORFs and their direction of translation, and colored boxes indicate predicted protein domains.

The 24 near-complete viral genomes identified in maize represent considerable taxonomic diversity, with putative members of the *Endornaviridae*, *Kitaviridae*, *Mycoalphaviridae*, *Tobaliviridae*, *Alphaflexiviridae*, *Betaflexiviridae*, *Tymoviridae*, *Potyviridae*, *Tombusviridae*, and *Secoviridae* recovered; these viral genomes were identified from leaf, root, anther, embryo, and seed transcriptomes (Fig. 4, Supplementary Table 7). Several were recovered from reproductive tissues, including an uncharacterized kita-like virus, a carla-like member of the *Betaflexiviridae,* a waikavirus (family *Secoviridae*), and a tymo-like virus. Three alphaflexi-like viruses were recovered from root samples, although whether plants or associated fungi are their natural hosts remains unclear. Six tombus-like viruses were recovered from leaf and root tissue and were assigned to the *Aureusvirus*, *Procenovirinae*, and *Rimosavirus* lineages based on RdRP phylogeny. An uncharacterized poty*-*like virus had particularly distinctive genome features. The 9.4 kb genome (k141_68953_SRR13398923) encoded canonical potyviral domains but lacked the N-terminal potyvirus P1 protease (pfam01577); moreover, its helper component proteinase domain (pfam00851) was encoded in a different reading frame from the remainder of the polyprotein. Finally, we also identified two uncharacterized viruses in seed transcriptomes: a 6.9 kb tymo-like virus (k119_25842_SRR17500057) and an 11.9 kb waika-like member of the *Secoviridae* (k141_792_SRR35107906). The latter encodes one large self-cleaving polyprotein with helicase, RdRP, protease, three coat protein domains, and the ORFX domain encoded in a different reading frame, which is conserved among waikaviruses. This uncharacterized *Secoviridae* shares a higher degree of sequence conservation with rice tungro spherical virus (RTSV) (NC_001632) than MCDV (U67839). The uncharacterized *Secoviridae* and RTSV have amino acid identities of 47.7% across the entire polyprotein and 64.8-68% for coat protein 1, coat protein 2, and the RdRP, whereas the uncharacterized *Secoviridae* and MCDV share 36.5% identity across the entire polyprotein and 46-56.9% for the same proteins. Together, these findings reveal substantial previously uncharacterized RNA virus diversity associated with maize, including divergent viruses detected in reproductive-related tissues.

The nine near-complete viral genomes identified in sorghum were assigned to the *Mycoalphaviridae*, *Tobaliviridae*, *Tymoviridae*, *Secoviridae*, and *Potyviridae* and were recovered from leaf, root, and stem transcriptomes (Fig. 5, Supplementary Table 7). Although the initial screen was restricted to viral orders containing known plant-associated members, some of these sequences likely represent viruses of other organisms associated with the transcriptome samples; for example, members of the *Mycoalphaviridae* infect fungi. Notably, a poty-like virus recovered from a sorghum root transcriptome had a compact genome of 6.9 kb encoding movement, helicase, protease, RdRP, and coat protein domains. Unlike canonical potyviruses, however, it lacked detectable N-terminal P1 protease (pfam01577) and helper component proteinase (pfam00851) domains despite containing a 280 nt 5’ UTR, which is considerably larger than other *Potyviridae*, such as MDMV and SCMV, which have 5’ UTRs of 139 and 149 nt, respectively. Read mapping of transcripts to assembled viral contigs was performed to validate genome assembly structure. None of the nine near-complete uncharacterized viruses were detected in sorghum reproductive tissues.

### RNA-seq of seed-grown maize and sorghum identifies viruses consistent with vertical transmission

To complement our analysis of public transcriptomes, we performed RNA-seq on young tissues from plants grown from surface-sterilized seed under aseptic conditions to identify viruses potentially transmitted through the seed. We analyzed 31 maize and sorghum samples originating from North America, South America, and Africa (Supplementary Table 8). Plants appeared healthy and showed no obvious symptoms of viral infection. Plant-associated viruses were detected in 3 of 18 maize samples and 3 of 13 sorghum samples, including both characterized and uncharacterized viruses (Table 1). The majority of viruses we identified in this analysis were persistent or cryptic, and encoded dsRNA genomes.

**Table 1.** Plant-associated viral contigs assembled from maize and sorghum samples sequenced in this study reveal putative vertical transmission of known and uncharacterized viruses.

| **Source** | **Location** | **Contig_ID** | **Length (kb)** | **Status** | **Family/order** | **Species** | **NCBI record** |
|---|---|---|---|---|---|---|---|
| Maize | Ecuador | 2A_SA_k141_23721 | 1.8 | Known | Partitiviridae | Maize associated partiti-like virus | MW063111.1 |
| Maize | Ecuador | 2A_SA_k141_89139 | 12.1 | Known | Mononegavirales | Maize suscal virus | MZ270532.1 |
| Maize | UT, USA | SOC_k141_55597 | 5.6 | Known | Totiviridae | Maize associated totivirus | MN428832.1 |
| Maize | Ecuador | 4D_SA_k141_33817 | 3.4 | Uncharacterized | Amalgaviridae | amalgavirus-like | NA |
| Maize | Ecuador | 2A_SA_k141_89154 | 7.5 | Uncharacterized | Yueviridae | yue-like virus | NA |
| Sorghum | Gambia | Sorghum_14_k141_72981 | 14.5 | Uncharacterized | Endornaviridae | endornavirus-like | NA |
| Sorghum | Mali | Sorghum_7_k141_28256 | 14.5 | Uncharacterized | Endornaviridae | endornavirus-like | NA |
| Sorghum | MN, USA | Sorghum_16_k141_33662 | 3.7 | Uncharacterized | Yueviridae | yue-like virus | NA |

In maize, we recovered maize suscal virus (MSuV), MATV, maize associated partiti-like virus, and uncharacterized viruses assigned to the *Amalgaviridae* and *Yueviridae* based on RdRP homology (Table 1). MSuV is an understudied negative-stranded RNA virus with an RdRP homologous to members of the *Mononegavirales* (pfam00946). MATV and members of the *Amalgaviridae* are small dsRNA viruses that lack known mechanisms for systemic movement and instead persist within their hosts through cell divisions and vertical transmission^37,38^. Both MSuV (leaf, anther, ear, and stem) and MATV (leaf, anther, seed, and root) were also identified in our metagenomic screening of publicly available transcriptomes across multiple tissue types (Supplementary Table 2). In sorghum, we recovered an uncharacterized endornavirus and yue-like virus. Members of the *Endornaviridae* have positive-sense ssRNA genomes, are transmitted through seed or pollen, and thought to be persistent in plants. Despite lacking a capsid protein and forming no conventional virions, their genomes encode a large polyprotein containing RdRP, helicase, and methyltransferase domains^39^. Together, the recovery of these viruses from plants grown from surface-sterilized seed is consistent with vertical transmission and demonstrates that seed-grown plants can harbor both characterized and uncharacterized members of the maize and sorghum viromes. MSuV is a candidate for VIGE in maize and sorghum (Table 2) because it belongs to a family whose members move systemically in plants and is vertically transmitted, suggesting it may access germline tissues.

**Table 2.** Candidate viruses for VIGE identified through virome analysis.

| **Source** | **Virus** | **Name/Contig_ID** | **Family assignment** | **Size (kb)** | **ORFs** | **Subgenomic promoter** | **RNA source** |
|---|---|---|---|---|---|---|---|
| Maize | Maize yellow mosaic virus | MaYMV | Luteoviridae | 5.6 | 6-7 | Yes | NCBI |
| Maize | Sugarcane mosaic virus | SCMV | Potyviridae | 9.6 | 1-2 | No | NCBI |
| Maize | Maize dwarf mosaic virus | MDMV | Potyviridae | 9.5 | 1-2 | No | NCBI |
| Maize | Sorghum mosaic virus | SrMV | Potyviridae | 9.5 | 1-2 | No | NCBI |
| Maize | Bermuda grass southern mosaic virus | BgSMV | Potyviridae | 9.6 | 1-2 | No | NCBI |
| Maize | Barley yellow striate mosaic virus | BYSMV | Rhabdoviridae | 12.7 | 10 | Yes | NCBI |
| Maize | Uncharacterized Carlavirus | k141_25913_SRR8857846 | Betaflexiviridae-like | 9.2 | 6 | Yes | NCBI |
| Maize | Uncharacterized Kitaviridae-like virus | k141_41704_SRR19159959 | Kitaviridae-like | 10.9 | 6 | Yes | NCBI |
| Maize | Uncharacterized Waikavirus | k141_792_SRR35107906 | Secoviridae-like | 11.9 | 1-2 | No | NCBI |
| Maize | Uncharacterized Tymoviridae-like virus | k119_25842_SRR17500057 | Tymoviridae-like | 6.9 | 2 | Yes | NCBI |
| Maize | Maize suscal virus | MSuV | Mononegavirales | 12 | 4 | Yes | This study |

### Candidate viruses for VIGE in maize and sorghum

Our virome analysis identified a subset of known and uncharacterized viruses with characteristics that make them candidates for development as viral vectors (Table 2). Candidates were prioritized based on their detection in reproductive or meristematic tissues, evidence consistent with vertical transmission, prevalence across independent transcriptome datasets, and availability of complete or near-complete genome sequences. Among known viruses, SCMV, MaYMV, MDMV, SrMV, BYSMV, and BgSMV were repeatedly detected in reproductive or meristematic tissues, while MSuV was recovered from plants grown from surface-sterilized seed. Several uncharacterized viruses, including kita-, betaflexi-, tymo-, and seco-like viruses, were also recovered from reproductive tissues (Supplementary Figs. 12-17) and represented near-complete genomes that could facilitate future vector development. All 11 candidates were identified from maize transcriptomes, however some species such as SrMV are known to infect sorghum. Together, these candidates provide a focused set of viruses for experimental evaluation of tissue tropism, systemic movement, cargo capacity, and potential use for delivery of genome-editing reagents.

### Vectorization and delivery of an SCMV isolate found in seed and reproductive tissues of maize

SCMV was the most prevalent known RNA virus detected in maize target tissues (Fig. 3a). We used the BLASTn results (Supplementary Table 2) from the homology-dependent identification of known viral contigs in maize to assess which SCMV isolates were most prevalent in seed and meristematic-related tissues. We identified 189 viral contigs with a top BLASTn match to SCMV isolate HZ7 (GenBank accession JX047424) in anther, ear, embryo, endosperm, SAM, and seed tissues (Fig. 6a). We then generated an infectious clone from viral contig k141_41290_SRR22826068, assembled from maize embryo transcriptome data, which shares 99.6% nucleotide identity to SCMV isolate HZ7 across the complete genome. We delivered the clone into maize by particle bombardment. Systemic infection was confirmed using an AmCyan fluorescent reporter *in planta* and by RT-PCR (Fig. 6b-d). Together, these findings establish SCMV isolate HZ7 as a prevalent genotype in maize reproductive tissues and demonstrate that an infectious clone can be generated from public sequence data. Future work will examine the feasibility of delivering gene editing reagents to *Z. mays* using SCMV viral vectors.

**Fig. 6.**
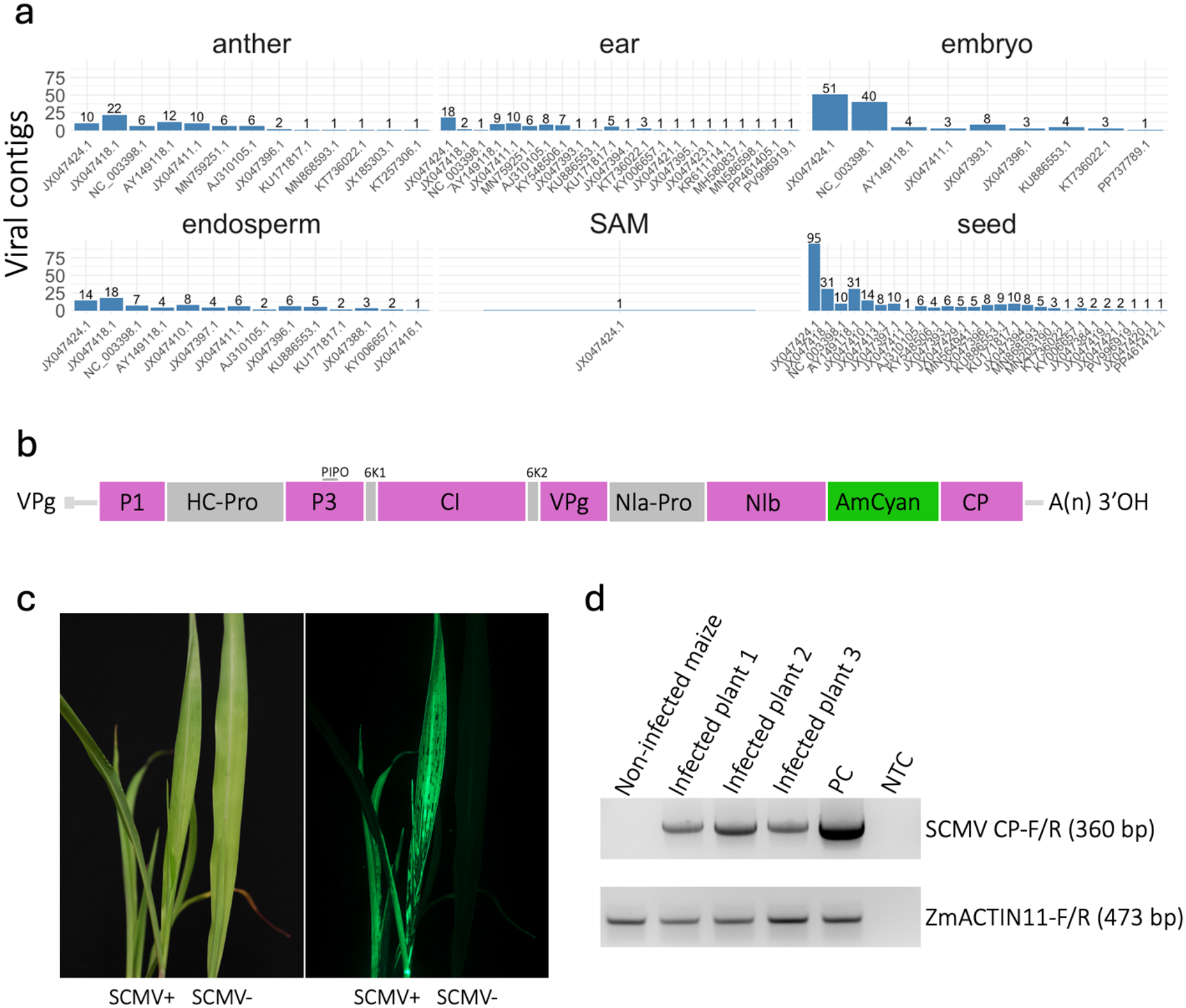
Rescue of SCMV isolate prevalent in reproductive and meristematic tissues of maize. (**a**) SCMV viral contig counts in maize across reproductive and meristematic tissues. GenBank accession numbers for the closest BLASTn match to assembled viral contigs are reported showing SCMV isolate HZ7 (JX047424) was the most prevalent. (**b**) SCMV structural genome organization with AmCyan fluorophore inserted between the Nlb and CP, using native protease cleavage sites. (**c**) Viral overexpression of AmCyan fluorophore in *Z. mays* three weeks post bombardment with plasmid DNA containing AmCyan-tagged SCMV isolate HZ7. (**d**) RT-PCR validation of SCMV infection in bombarded *Z. mays* plants. Lane 1 template is an RNA sample from a non-infected plant, lanes 2-4 are RNA samples from infected *Z. mays* plants showing AmCyan fluorescence.

## Discussion

Public sequence archives provide a resource for understanding viral diversity and identifying candidate viral vectors. By analyzing 19,758 maize and sorghum RNA-seq libraries, we characterized the viromes of two major cereals and identified candidate viruses for use as vectors from reproductive and meristematic tissues. We then reconstructed an infectious sugarcane mosaic virus clone from a public maize embryo transcriptome and demonstrated systemic infection and its ability to propagate and express a fluorescent reporter gene in maize. This experiment connects sequence discovery to vector development, showing that archived transcriptomes can yield functional viral reagents without access to the original biological isolate.

Our survey expands the catalog of viruses associated with maize and sorghum. We recovered 153 known plant-associated viral species from maize and 44 from sorghum, with 23 shared between these two crops. In addition, we report 333 uncharacterized viral sequences, including 33 near-complete genomes. These findings complement a recent survey of more than 17,000 rice transcriptomes^33^ and demonstrate the value of public RNA-seq collections for studying cereal-associated viral diversity. Requiring tissue metadata during dataset selection allowed us to relate each detected virus to its tissue of origin and prioritize candidates for vector development. Recovery of viruses from seedlings grown from surface-sterilized seed also provides evidence consistent with vertical transmission and captures a component of these viromes that may be overlooked by surveys of symptomatic leaf tissue.

Tissue association provides a basis for prioritizing candidate viruses but does not establish tissue tropism or germline access. Public transcriptomes differ in tissue representation, sequencing depth and experimental design, and detection counts were not normalized to library number or sequencing depth. Consequently, difference among tissues cannot be interpreted as differences in viral prevalence. Repeated detection in seed, embryo, or shoot apical meristem datasets from independent BioProjects nevertheless identifies candidates for experimental investigation. Barley yellow striate mosaic virus, which has mediated heritable editing in wheat^23^, was detected in reproductive and meristematic tissues in each of the four BioProjects in which it occurred in maize. This observation supports the rationale for considering tissue association, although its predictive value across other viruses remains untested. Ultimately, heritable editing requires delivery of functional editing regents to cells that contribute to the germline, a property that cannot be inferred from detection in a bulk tissue sample alone.

Potyviruses are a compelling starting point for VIGE in maize and sorghum, because they are repeatedly detected in relevant tissues and have established methods for vector engineering. *Potyviridae* was the most highly represented family of plant-associated viruses in maize transcriptomes, and SCMV was detected across reproductive, meristematic and vegetative tissue. Previous studies have also detected SCMV in developing maize embryos and demonstrated seed transmission^40,41^. MDMV, SrMV, and BgSMV were detected in target tissues, and BgSMV was the only known virus detected in these tissues in both crops. SCMV and MDMV have been engineered for heterologous protein expression or virus-induced gene silencing^42,43^, and sgRNA delivery has extended genome editing to potyvirus vectors^44,45^. Their polyprotein organization imposes constraints on inserted cargo, which must preserve translational reading frames and post-translational proteolytic processing^46^. These requirements make sgRNA design and compatibility with the viral genome important considerations in developing cereal-infecting potyviruses for VIGE.

We selected SCMV to test whether a candidate virus identified through transcriptome mining could be reconstructed as a functional vector. A genome assembled from a public maize embryo transcriptome shared 99.6% nucleotide identity with SCMV isolate HZ7 across the complete genome. The synthesized clone accommodated an AmCyan reporter and established systemic infection after delivery to maize. This result demonstrates that the assembled sequence was sufficient to build an infectious clone capable of expressing foreign cargo. The embryo origin of the sequence and repeated detection of closely related sequences in reproductive and meristematic tissues provide a rationale for testing its utility in heritable editing. However, neither systemic infection nor reporter gene expression establishes that the engineered vector retains access to cells that contribute to the germline. Whether it can deliver functional editing reagents and generate heritable mutations remains to be determined.

The uncharacterized viral genomes described here extend the range of candidate vectors beyond established cereal viral vectors. Near-complete kita-, carla-, tymo-, and waika-like viral sequences identified in reproductive tissues represent potential starting points for vector development, although their ability to infect plants, movement within the host, and capacity to accommodate foreign cargo will need to be evaluated. Reconstruction also presents practical challenges: viral genome termini are often essential for replication but may be incompletely recovered from transcriptome data and difficult to resolve without the original material^47–49^. Successful rescue of SCMV shows that access to the original isolate is not always necessary, but does not establish that the uncharacterized genomes can be reconstructed directly. Public repositories can therefore serve as sources of sequences for functional viral reagents, with the feasibility of reconstruction requiring evaluation for each candidate.

Several limitations also affect interpretation of the survey. Viral sequences in plant RNA-seq data can originate from associated fungi or insects, surface pollen, or laboratory contamination^33,50^. Restricting uncharacterized sequences to orders containing plant-associated viruses does not establish their biological hosts. Detection of cowpea mild mottle virus and citrus yellow vein clearing virus in multiple BioProjects identifies associations worth investigating^51–53^ but does not demonstrate infection of maize. Cross-contamination during sample collection, nucleic acid extraction, library preparation, or sequencing remains an alternative explanation. Virus-host compatibility can also be genotype dependent^54–56^, so successful infection in one genetic background does not establish applicability across maize or sorghum germplasm.

Together, our analyses provide an expanded, tissue-annotated catalog of maize- and sorghum-associated viruses and a set of viral candidates for development as genome-editing vectors. Reconstruction of SCMV establishes a route from archived transcriptomes to functional viral reagents. Testing whether this vector delivers editing reagents to cells that contribute to the germline, while characterizing the host range and tissue tropism of additional candidates, will determine how broadly this approach can support heritable genome editing in cereals.

## Methods

### RNA-seq data generated in this study

Maize and sorghum seeds were surface sterilized for 10 min in 70% bleach, washed three times with sterile water, and germinated on ½-strength MS medium. Approximately 100 mg of young leaf tissue was collected from seedlings under aseptic conditions. Total RNA was extracted using the RNeasy Mini Kit for Plants (Qiagen Inc., Valencia, CA, USA) and treated with RQ1 RNase-Free DNase (Promega, Madison, WI, USA). Total RNA from 31 samples was subjected to rRNA depletion using the QIAseq FastSelect rRNA Depletion Kit (Qiagen Inc., Valencia, CA, USA). Strand-specific libraries were prepared using the Watchmaker Stranded Total RNA Library Prep Kit (Watchmaker Genomics, Boulder, CO, USA). Libraries were pooled and sequenced at the University of Minnesota Genomics Center on an AVITI platform using 2 × 150 bp paired-end sequencing, generating approximately 50 million paired-end reads per sample. Sequence data were transferred to the Minnesota Supercomputing Institute for subsequent analysis.

### Public RNA-seq data accessed

The NCBI SRA was searched in November 2025 for publicly available maize and sorghum transcriptome datasets. Searches using the keywords *Zea* (organism), transcriptomic (source), and paired (layout) identified 36,834 SRA samples for *Zea* spp.; searches using *Sorghum* (organism), transcriptomic (source), and paired (layout) identified 11,807 SRA samples for *Sorghum* spp. The XML metadata was downloaded for all identified SRA samples and parsed to extract tissue, geographic location, and species information. Datasets lacking tissue-type metadata were excluded. To maximize representation of less frequently sampled tissues, all datasets derived from anther, embryo, ear, endosperm, epidermis, inflorescence, internode, shoot apical meristem, and seed were retained. For more highly represented tissues, including leaf, root, and stem, up to ten SRA samples per BioProject were selected to reduce overrepresentation of individual studies. The final dataset consisted of 13,686 maize and 6,072 sorghum SRA samples. SRA files were downloaded with the SRA Toolkit v2.10.4^57^ using the ‘prefetch’ and ‘fasterq-dump’ commands to generate fastq files.

### Contig assembly and identification of known viruses

Paired-end RNA-seq reads were trimmed using TrimGalore v0.6.10^58^ with a Phred quality threshold of 25. Trimmed reads were *de novo* assembled into contigs using MEGAHIT v1.2.9^59^. To remove host-derived sequences, contigs were aligned to the maize B73 (GCA_902167145.1)^60^ or sorghum BTx623 (GCF_000003195.3)^61^ reference genomes using BLASTn with an E-value cutoff of 1 x 10^-5^, ≥60% nucleotide identity, and ≥50% query coverage. Contigs with significant alignments to plant genomes were removed. The remaining contigs were searched against NCBI and UniProt viral protein databases using DIAMOND BLASTx v0.9.13^62^ with an E-value cutoff of 1 x 10^-3^. Contigs with alignments covering ≥50% of a viral protein and ≥20% amino acid identity were retained. CheckV v1.0.3^63^ was then used to identify contigs containing predicted viral genes and to trim chimeric host-virus sequences. Putative viral contigs were subsequently searched against NCBI viral nucleotide records using BLASTn. Contigs sharing ≥75% nucleotide identity over ≥50% of their length with a known viral sequence were classified as known viruses; contigs below this threshold were retained as putative uncharacterized viruses. Known viruses were considered “plant-associated” if a plant common name was included in the virus common name designated by the International Committee on Taxonomy of Viruses (ICTV).

### Identification of uncharacterized viruses

The remaining putative viral contigs were analyzed to identify uncharacterized viral genomes. Prodigal v2.6.3^64^ was used to predict open reading frames. Predicted peptides were searched for viral RdRP domains using HMMER v3.3.2^65^ and hidden Markov models (HMMs) described by^31^. Contigs with a bit score of ≥50 and ≥50% HMM coverage were retained as uncharacterized viral contigs. RdRPs were then classified by viral order using palm_annot.py^28^, which identifies the conserved catalytic palmprint motifs A, B, and C. Viral contigs assigned to orders containing plant-associated viruses were retained for further analysis. Uncharacterized viral contigs were deduplicated using CD-HIT v4.6.1^66^ based on RdRP amino acid identity. Deduplicated RdRP sequences were subsequently validated using the NCBI Conserved Domain Search^67^.

### Viral genome annotation and phylogeny of uncharacterized viruses

To perform structural and functional annotation of uncharacterized viral contigs, Prokka v1.14.6^68^ was used with the UniProt database of known viral peptides (taxonomy_id:10239), HMM profiles from the Virus Orthologous Groups Database (VOGDB)^69^, and the kingdom parameter set to ‘Viruses’. Trimmed RNA-seq reads were mapped back to viral contig assemblies using Bowtie2 v2.5.3^70^, and alignments were manually reviewed in Geneious Prime 2025.1.3 (https://www.geneious.com) to validate each structural annotation. Annotated viral genomes were visualized using gggenomes v1.1.3^71^ in R studio v2025.09.2+418^72^. Sequences upstream and downstream of annotated terminal ORFs, were extracted and searched against unfiltered contig assemblies from the corresponding SRA dataset using BLASTn to identify additional genome segments for multipartite viruses.

For phylogenetic analysis, annotated RdRP sequences were extracted from the uncharacterized viral genomes. Reference RdRP sequences (n=1807) from ICTV-classified members of the *Kitrinoviricota* and *Pisuviricota* phyla were downloaded using NCBI Batch Entrez and translated in Geneious Prime 2025.1.3 (https://www.geneious.com). Reference and uncharacterized RdRP sequences were aligned using the MAFFT v7.475 E-INS-i algorithm^73^. Multiple sequence alignments were trimmed using default settings of trimAl v1.4.1^74^, and maximum-likelihood phylogenetic trees were constructed with 1000 bootstrap replicates using RAxML-NG v2.0.0^75^ and visualized with iTOL v7.6^76^.

### Selection of candidate viruses for vector development

Candidate viruses for VIGE in maize and sorghum were selected based on tissue distribution, prevalence, and genome completeness. For known viruses, prevalence was assessed based on the number of BioProjects in which each virus was detected rather than the number of individual SRA datasets or viral contigs, thereby reducing potential bias from multiple virus-containing samples within a single study. Candidates were prioritized based on their detection in target tissues (seed, embryo, and SAM) across independent BioProjects. Uncharacterized viruses were selected based on detection in target tissues and availability of near-complete genome assemblies, as assessed by genome organization and predicted protein domain content relative to members of their putative families. For RNA-seq data generated in this study, viruses recovered from plants grown from surface-sterilized seed under aseptic conditions were considered candidates because their detection was consistent with vertical transmission as a proxy for access to germline tissues. Data were visualized in R studio v2025.09.2+418^72^.

### Vectorization and delivery of SCMV rescued from public RNA sequence data

We vectorized known viral contig k141_41290_SRR22826068 assembled from maize embryo RNA, which had a 99.6% nucleotide identity to SCMV isolate HZ7 (JX047424). We inserted the AmCyan fluorophore between Nlb and CP, using native protease cleavage sites. On the 5’ end of AmCyan we duplicated 5 amino acids ‘SGQVD’ from the 5’ end of the CP, and on the 3’ end of AmCyan we inserted 11 amino acids ‘REDYNEEVIHQ’ from the 3’ end of Nlb with codon-optimization of the duplicated cleavage sites to prevent recombination. DNA fragments were BsaI and AarI domesticated using native SNP sites present in other full length SCMV genomes available on NCBI, synthesized (Twist Bioscience, San Francisco, CA, USA), and subcloned into the -L2 vector pEM2077 (Addgene plasmid #264015) using a BsaI-based Golden-Gate dropout of a chloramphenicol/*ccdB* cassette. The subcloning vectors were similarly assembled into the T-DNA L2 backbone pARS1693 (Addgene plasmid #264014) using AarI-based Golden-Gate cloning to generate the final SCMV-AmCyan construct pEM2078 (Addgene plasmid #264016). The L2 backbone pARS1693 (Addgene plasmid #264014) contains the P19 VSR component from tomato bushy stunt virus (TBSV) expressed by the switchgrass ubiquitin promoter *PvUbi2* and has demonstrated utility for viral delivery in plants. The final vectorized viral genome was expressed by the *CmYLCV* minimal promoter and followed by an HDV ribozyme and *AtHSP* terminator sequence.

Particle bombardment was done as previously described^77^. Briefly, 5 μg of the SCMV construct was added to 50 μl of 60 mg/mL gold particles (Bio-Rad Life Science, Hercules, CA, USA). Next, 25 μl of 2.5 M calcium chloride and 10 μl of 0.1 M spermidine were premixed, added to gold particles, and spun down at 2700 xg. The pellet was washed with 150 μl of 100% ethanol and resuspended in 50 μl of 100% ethanol for bombardment. The *Z. mays* variety Sunglow was grown for 2 weeks at 22-24°C with approximately 16 hours of light (200–350 μmol m−2 s−1) per day until the 2 leaf stage or approximately a 14 cm height. The abaxial side of the leaf was fixed on a flat surface and inserted into PDS-1000/He (Bio-Rad Life Science, Hercules, CA, USA). The leaves were bombarded under −28 in Hg using the flow guide barrel (Hermes Biomaterials Inc, Ames, IA, USA) at a 6 cm distance with a 450 psi rupture disc. Bombarded plants were misted with water and covered with dome. Two weeks after bombardment, the Xite Fluorescence Flashlight System (Electron Microscopy Sciences, PA, USA) was utilized for AmCyan fluorescence tracking *in planta* as previously described^19^. SCMV infection was confirmed using the OneTaq One-Step RT-PCR Kit (New England Biolabs, Ipswich, MA, USA) following the manufacturer’s recommendations with primers for the SCMV isolate HZ7 CP (5’-CAGACAGGAGGCTCTAGTGG-3’, 5’-ATCCCCATCCATCATCGTCC-3’) and *ZmACTIN11* (5’-CTCCCACATGCCATTCTTCG-3’, 5’-TGATCTTCATGCTGCTTGGC-3’). SCMV plasmid DNA and *Z. mays* gDNA were used as template for positive controls for each primer pair, respectively.

## Author Contributions

J.B. wrote the manuscript with input from all authors. D.V. and J.B conceived the study and designed experiments. C.A. assisted with metadata curation, fluorescence imaging, and RT-PCR. E.M. and S.E. assisted with pipeline development and candidate selection. N.K. and A.S. assisted with sample collection, RNA extraction, RNA sequencing, analysis, and candidate selection. R.K. and R.A. conducted the phylogenetic and taxonomic analyses of uncharacterized viral contigs. E.M. and J.H.K constructed the SCMV vector and conducted particle bombardment. All authors reviewed and edited the manuscript.

## Acknowledgements

We would like to acknowledge Dr. Andrew Leakley, Dr. Dean Malvick, and Dr. Robert Alvarez-Quinto for kindly providing seed for maize and sorghum accessions that were used for RNA sequencing conducted in this study. Additionally, we would like to thank the Minnesota Supercomputing Institute for coding and software assistance.

## Abbreviations

VIGE: Virus-induced genome editing
RdRP: RNA-dependent RNA polymerase
MATV: Maize associated totivirus
MCMV: Maize chlorotic mottle virus
SCMV: Sugarcane mosaic virus
SrMV: Sorghum mosaic virus
MDMV: Maize dwarf mosaic virus
MCDV: Maize chlorotic dwarf virus
MSV: Maize streak virus
MMV: Maize mosaic virus
MRFV: Maize rayado fino virus
MStV: Maize stripe virus
MLN: Maize lethal necrosis
TRV: Tobacco rattle virus
sgRNA: Single guide RNA
BSMV: Barley stripe mosaic virus
FoMV: Foxtail mosaic virus
PVX: Potato virus X
BYSMV: Barley yellow striate mosaic virus
TRSV: Tobacco ringspot virus
ALSV: Apple latent spherical virus
TEV: Tobacco etch virus
TuMV: Turnip mosaic virus
SAM: Shoot apical meristem
SRA: Sequence Read Archive
MaYMV: Maize yellow mosaic virus
BgSMV: Bermuda grass southern mosaic virus
HMMs: Hidden Markov Models
SCSV: Sorghum chlorotic spot virus
ACV2: Alloteropsis cryptic virus 2
RCDaV: Rice curl dwarf-associated virus
MMaV: Morogoro maize-associated virus
MaPV: Maize-associated picornavirus
RTSV: Rice tungro spherical virus
MSuV: Maize suscal virus
RDR1: RNA-dependent RNA polymerase 1
VIGS: Virus-induced gene silencing
CHLI: Magnesium chelatase subunit I
TBSV: Tomato bushy stunt virus
ICTV: International Committee on Taxonomy of Viruses

## Availability of data and materials

All code run throughout this study utilized open-source software described in methods, and is available at https://github.com/botki009/Maize_and_sorghum_virome_code. Raw RNA-seq reads generated in this study were deposited to NCBI under BioProject PRJNA1481232. SRA accession numbers for publicly available RNA sequence data downloaded from NCBI are listed in Table S1.

