## Supplementary Figures for "Maize and sorghum transcriptomes reveal viral diversity and candidate vectors for genome editing"

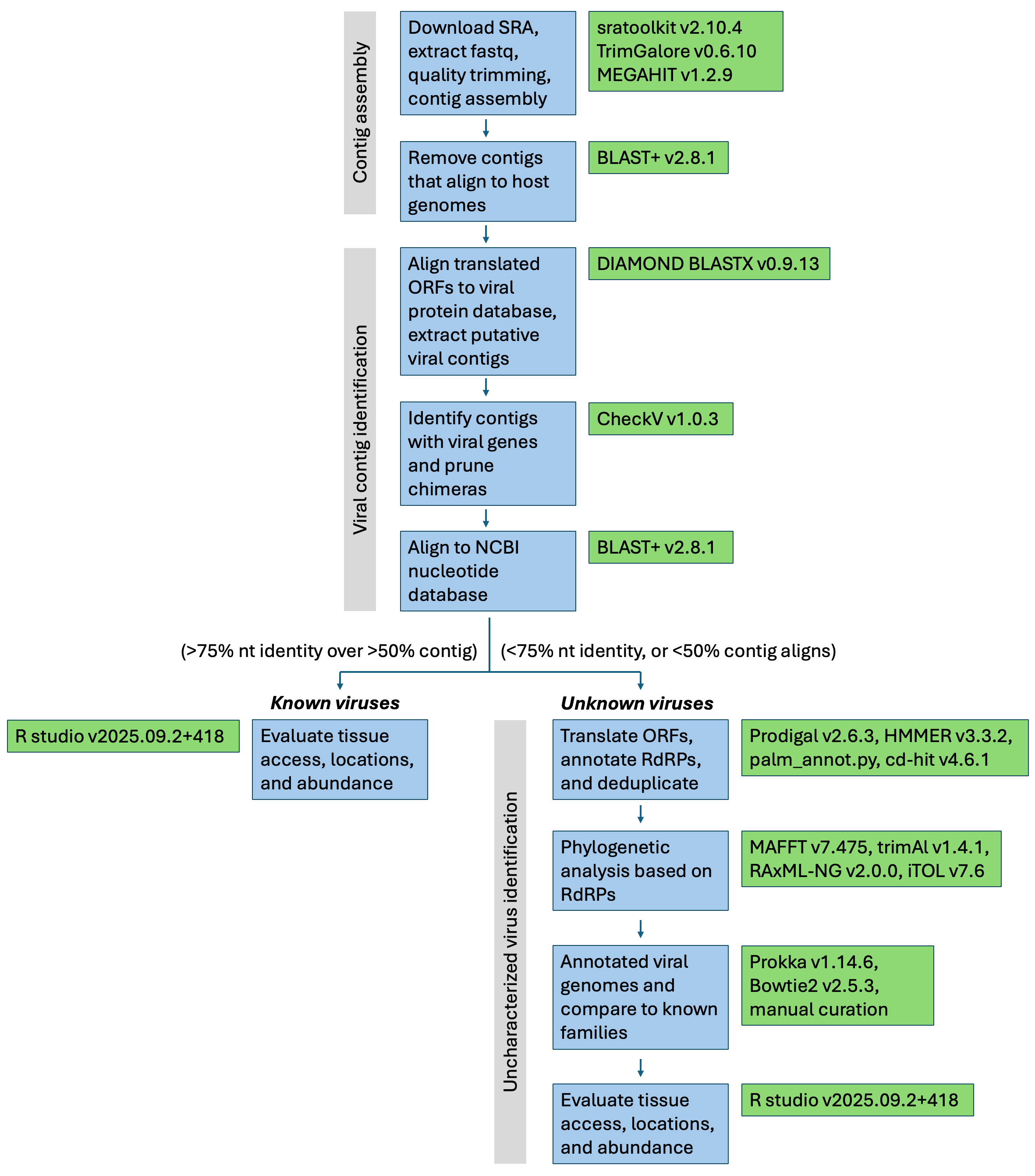

Figure S1. A bioinformatic pipeline, modified from Zhu et al., 2025, for virome analysis.

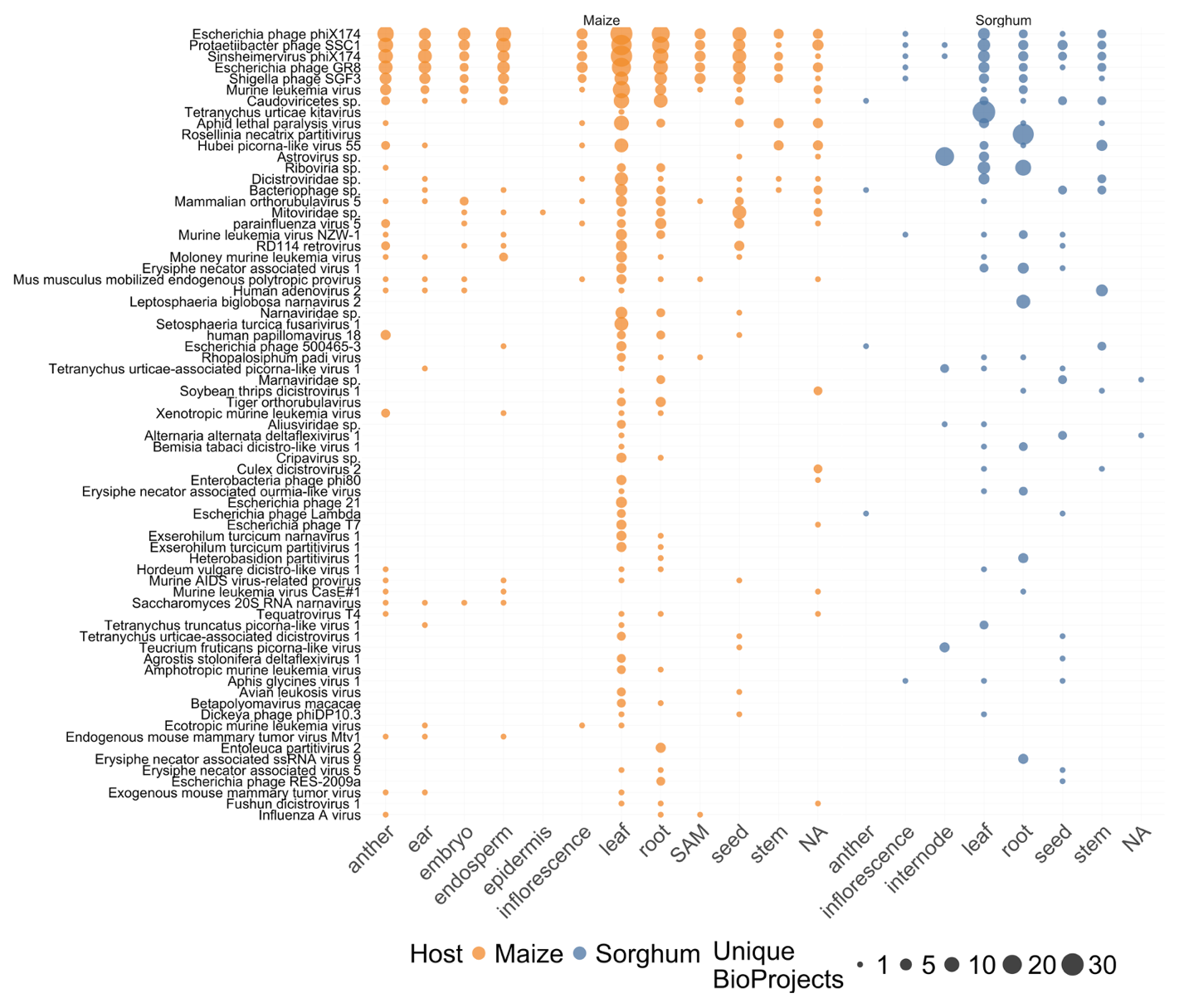

Figure S2. The most abundant non-plant-associated virus species identified from maize and sorghum transcriptome samples per host tissues. The number of BioProjects was used to count occurrences. Most abundant is defined as being in the top 50% of all occurrences.

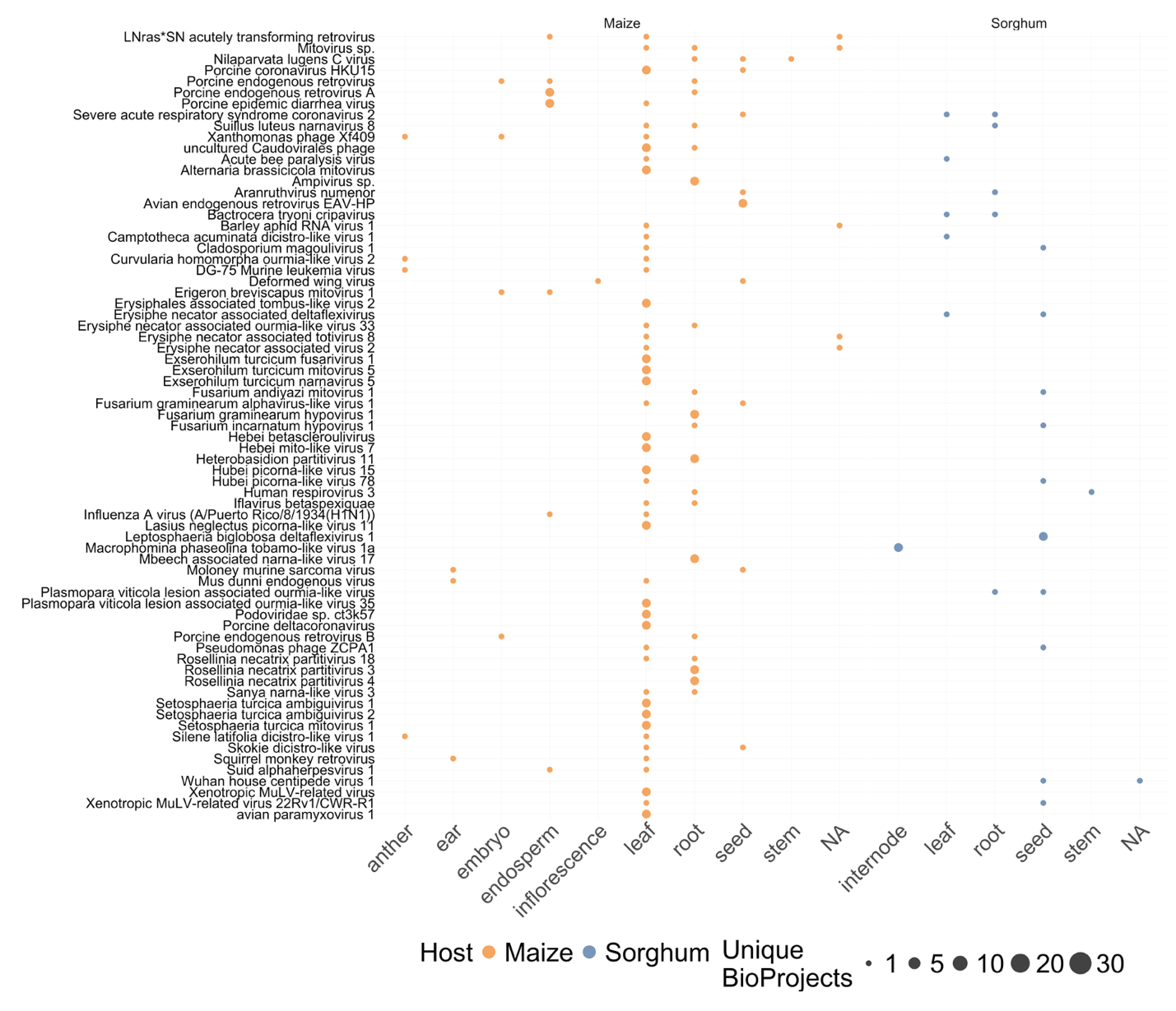

Figure S3. The least abundant non-plant-associated virus species identified from maize and sorghum transcriptome samples per host tissues. The number of BioProjects was used to count occurrences. Least abundant is defined as being in the bottom 50% of all occurrences.

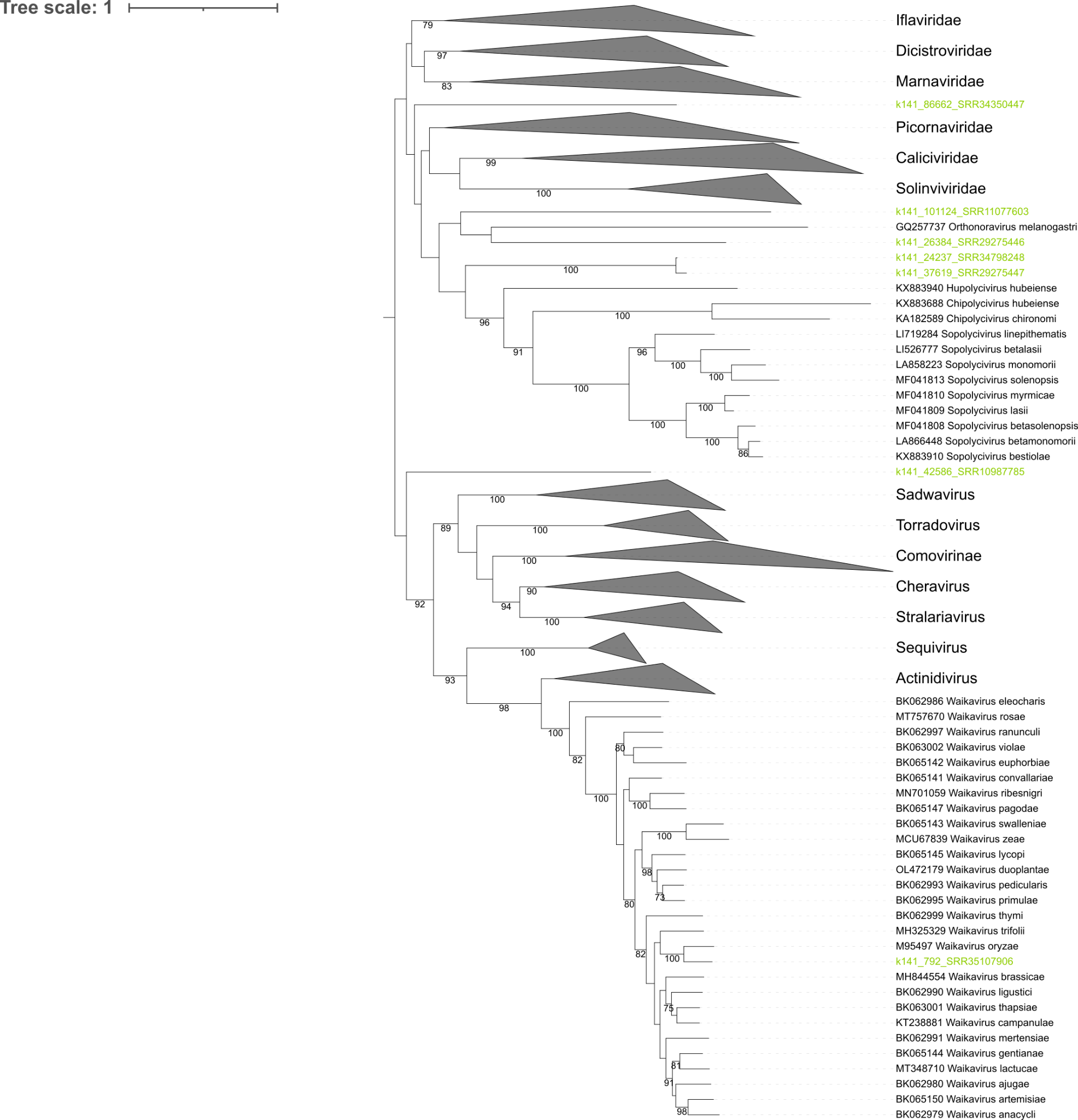

Figure S4. Phylogenetic analysis of uncharacterized viral contigs in the *Picornavirales*. Viral contig k141_792_SRR35107906 was classified as a waikavirus, k141_42586_SRR10987785 and k141_26384_SRR29275446 were seco-like, k141_37619_SRR29275447 and k141_24237_SRR34798248 were polycipi-like, k141_86662_SRR34350447 was picorna-like, and k141_101124_SRR11077603 was orthonora-like. Bootstrap values above 70 are shown. Gray triangles indicate collapsed groups.

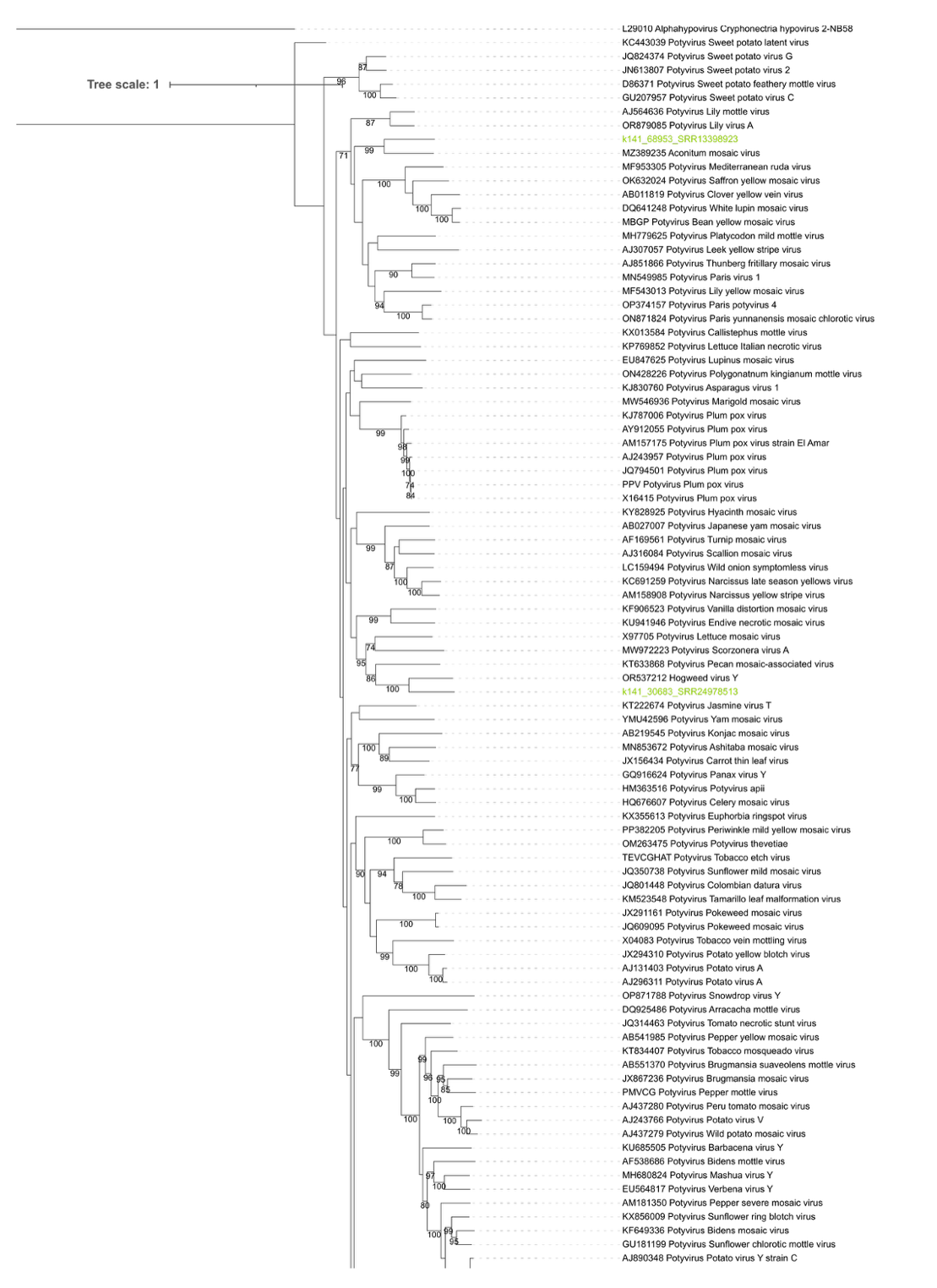

Figure S5. Phylogenetic analysis of uncharacterized viral contigs in the *Potyviridae*. Viral contig k141_68953_SRR13398923 and k141_30683_SRR24978513 were classified as novel *Potyviridae* members. Bootstrap values above 70 are shown.

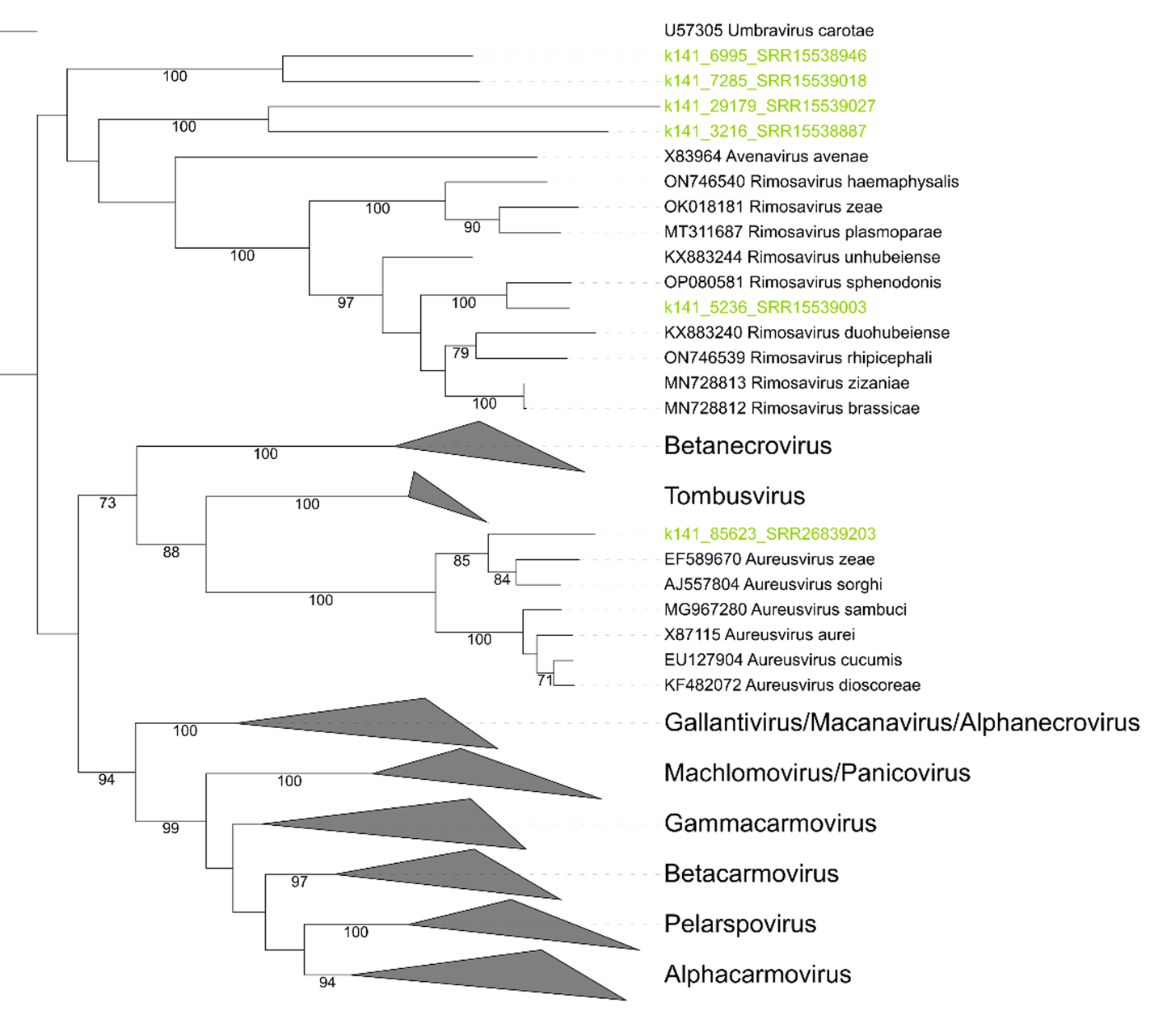

Figure S6. Phylogenetic analysis of uncharacterized viral contigs in the *Tombusviridae*. Viral contigs k141_3216_SRR15538887, k141_6995_SRR15538946, k141_7285_SRR15539018, k141_29179_SRR15539027 grouped in the *Procedovirinae*, while k141_5236_SRR15539003 was classified as a rimosavirus, and k141_85623_SRR26839203 grouped with the genus *Aureusvirus*. Bootstrap values above 70 are shown. Gray triangles indicate collapsed groups.

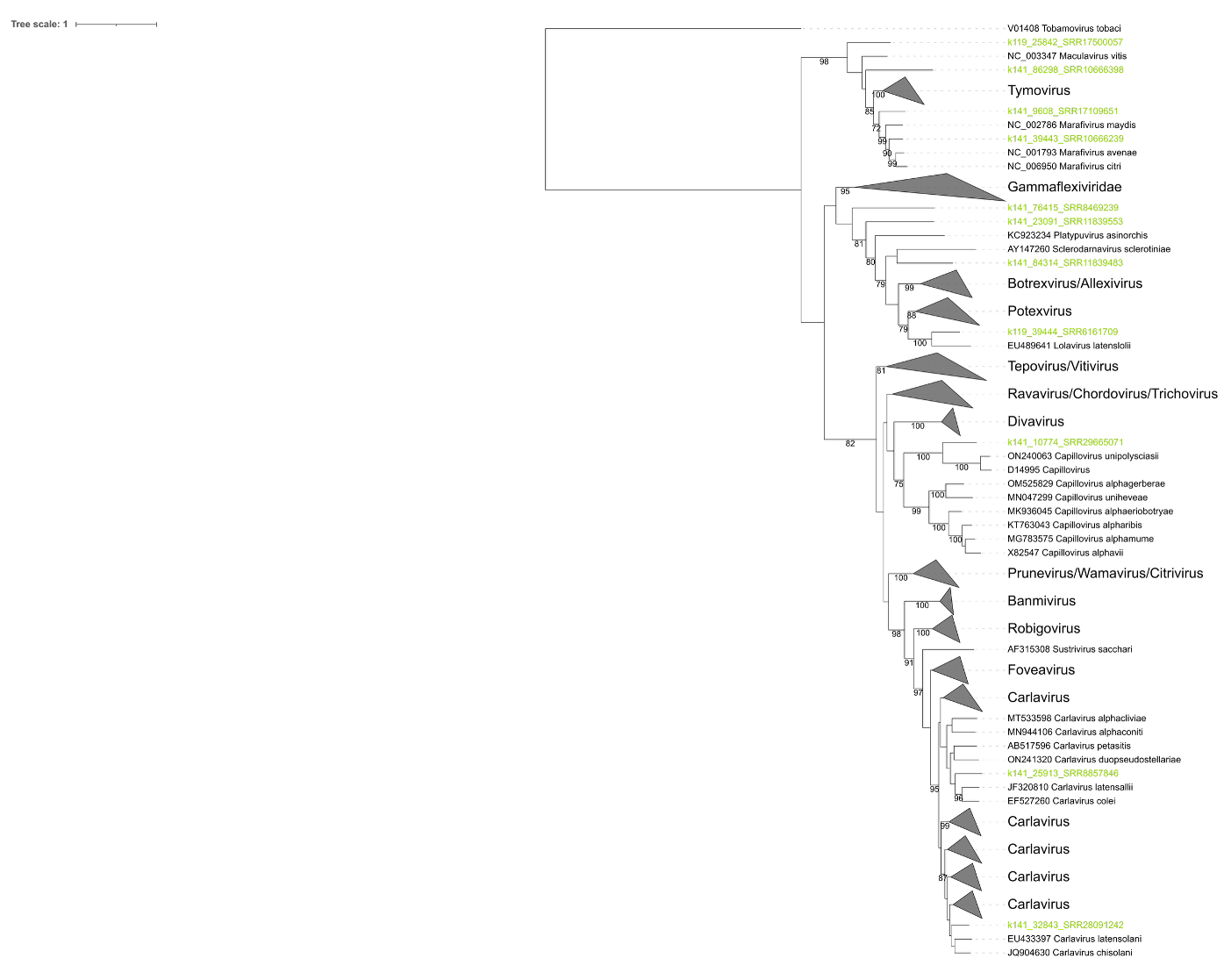

Figure S7. Phylogenetic analysis of uncharacterized viral contigs in the *Tymovirales*. Viral contig k141_84314_SRR11839483, k141_23091_SRR11839553, and k141_76415_SRR8469239 were classified as alphaflexi-like, k141_9608_SRR17109651, k119_25842_SRR17500057, k141_39443_SRR10666239, k141_86298_SRR10666398 grouped with *Tymoviridae*, k119_39444_SRR6161709, k141_32843_SRR28091242, k141_10774_SRR29665071, and k141_25913_SRR8857846 were betaflexi-like, with k141_25913_SRR8857846 representing a novel carlavirus. Bootstrap values above 70 are shown. Gray triangles indicate collapsed groups.

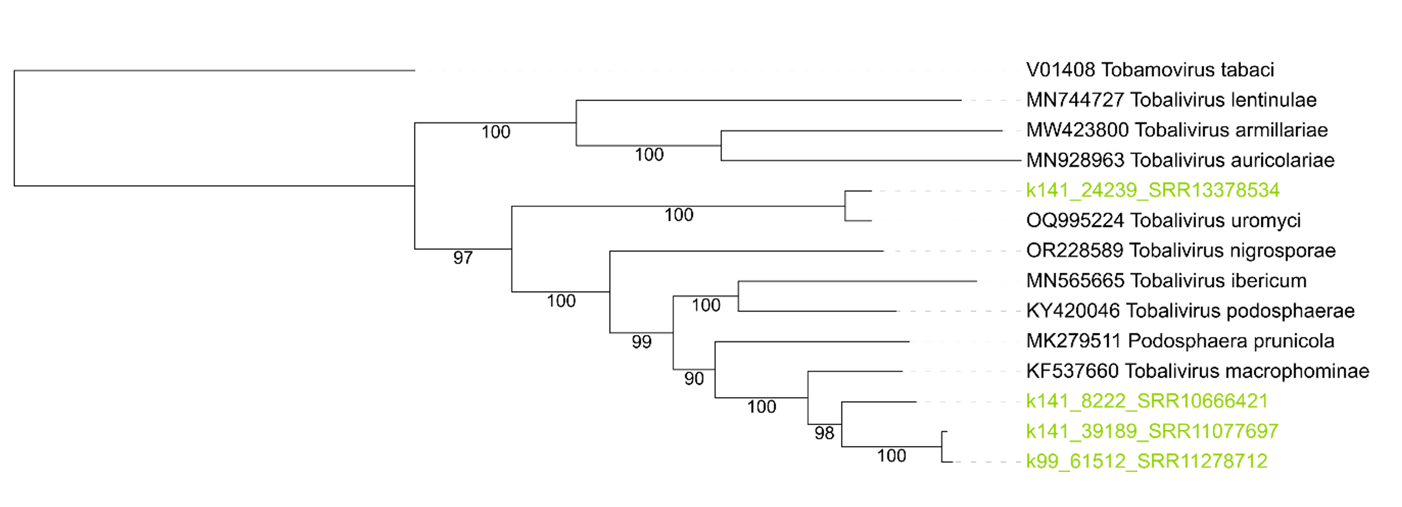

Figure S8. Phylogenetic analysis of uncharacterized viral contigs in the *Tobaliviridae*. Viral contigs k99_61512_SRR11278712, k141_24239_SRR13378534, k141_8222_SRR10666421, and k141_39189_SRR11077697 grouped with the *Tobaliviridae*. Bootstrap values above 70 are shown.

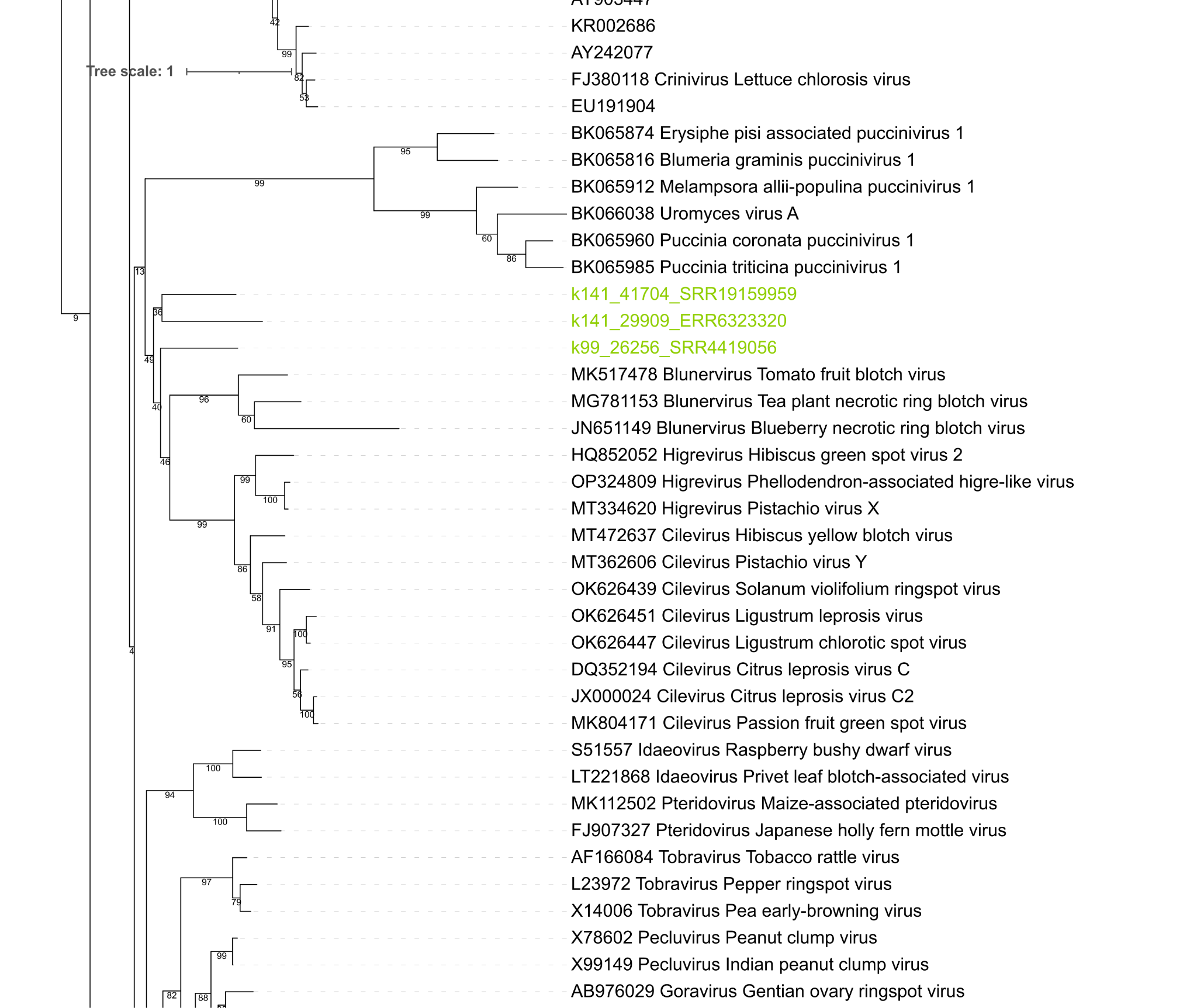

Figure S9. Phylogenetic analysis of uncharacterized viral contigs in the *Alsuviricetes*. Viral contigs k141_29909_ERR6323320, k99_26256_SRR4419056, and k141_41704_SRR19159959 grouped with the *Kitaviridae*. Pucciniviruses are seen above as the closest outgroup. Bootstrap values above 70 are shown.

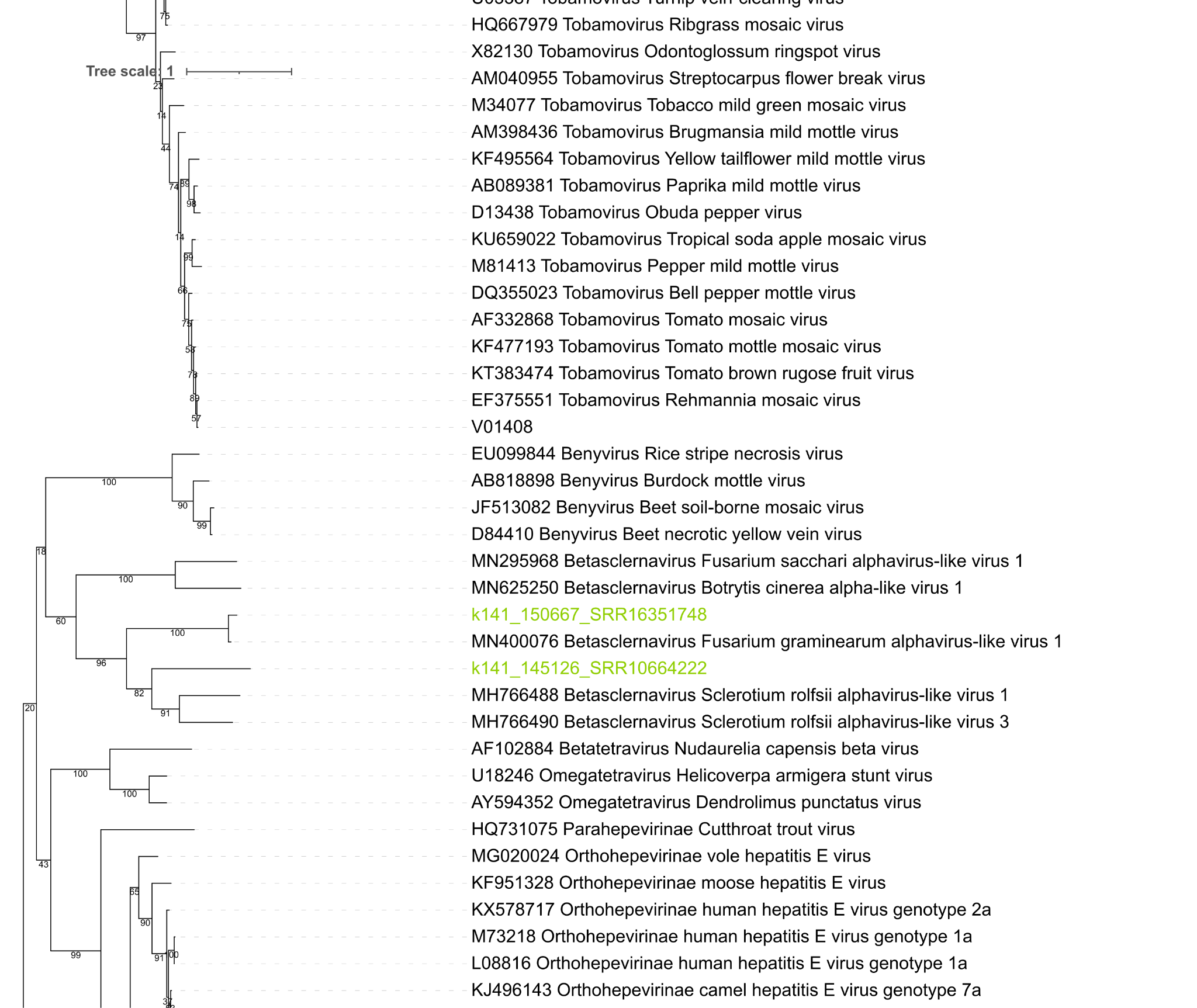

Figure S10. Phylogenetic analysis of uncharacterized viral contigs in the *Alsuviricetes*. Viral contigs k141_150667_SRR16351748 and k141_145126_SRR10664222 grouped in the *Mycoalphaviridae*, a virus family where fungi are the natural hosts. Bootstrap values above 70 are shown.

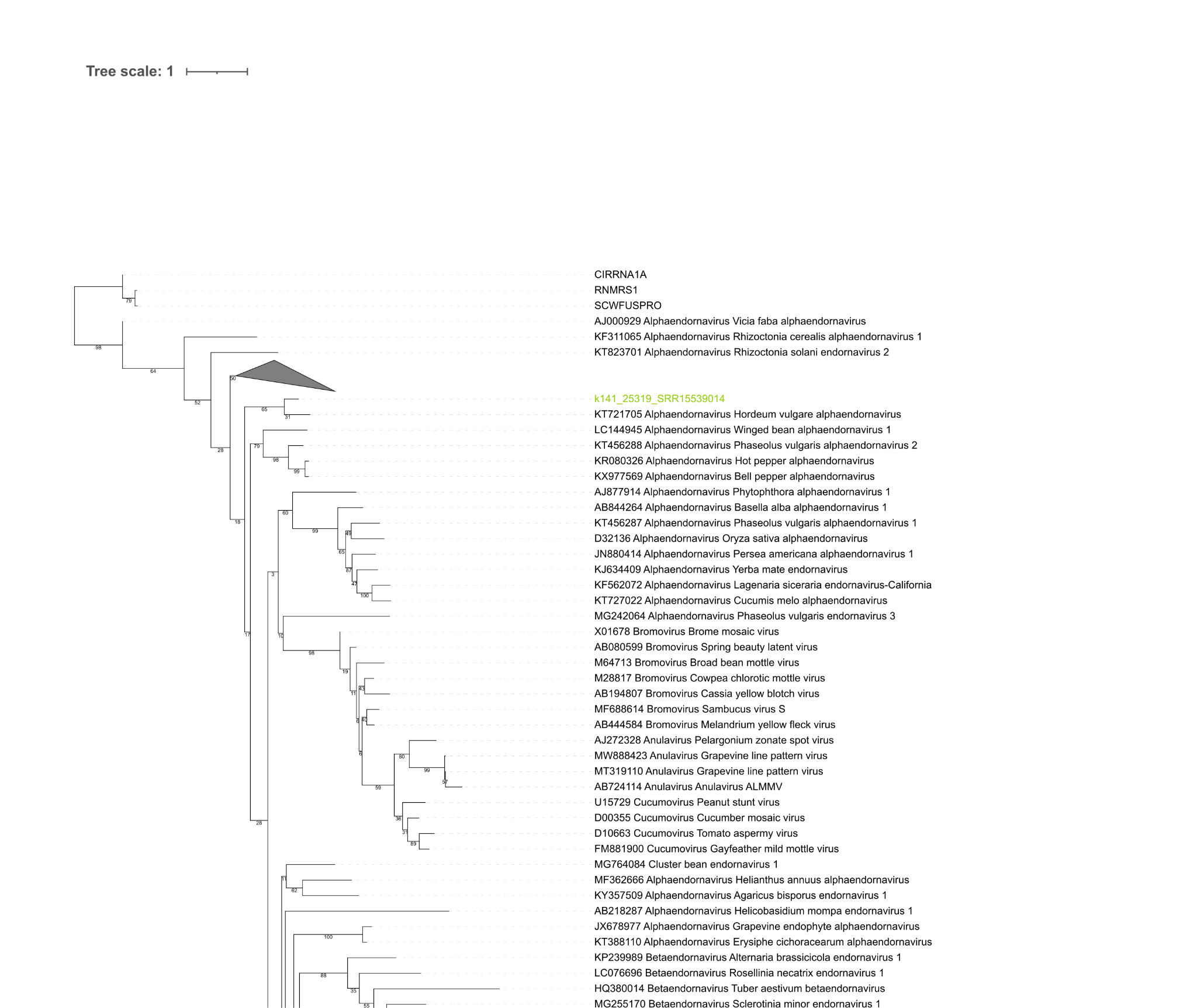

Figure S11. Phylogenetic analysis of uncharacterized viral contigs in the *Alsuviricetes*. Viral contig k141_25319_SRR15539014 grouped with the genus *Alphaendornavirus*. Bootstrap values above 70 are shown.

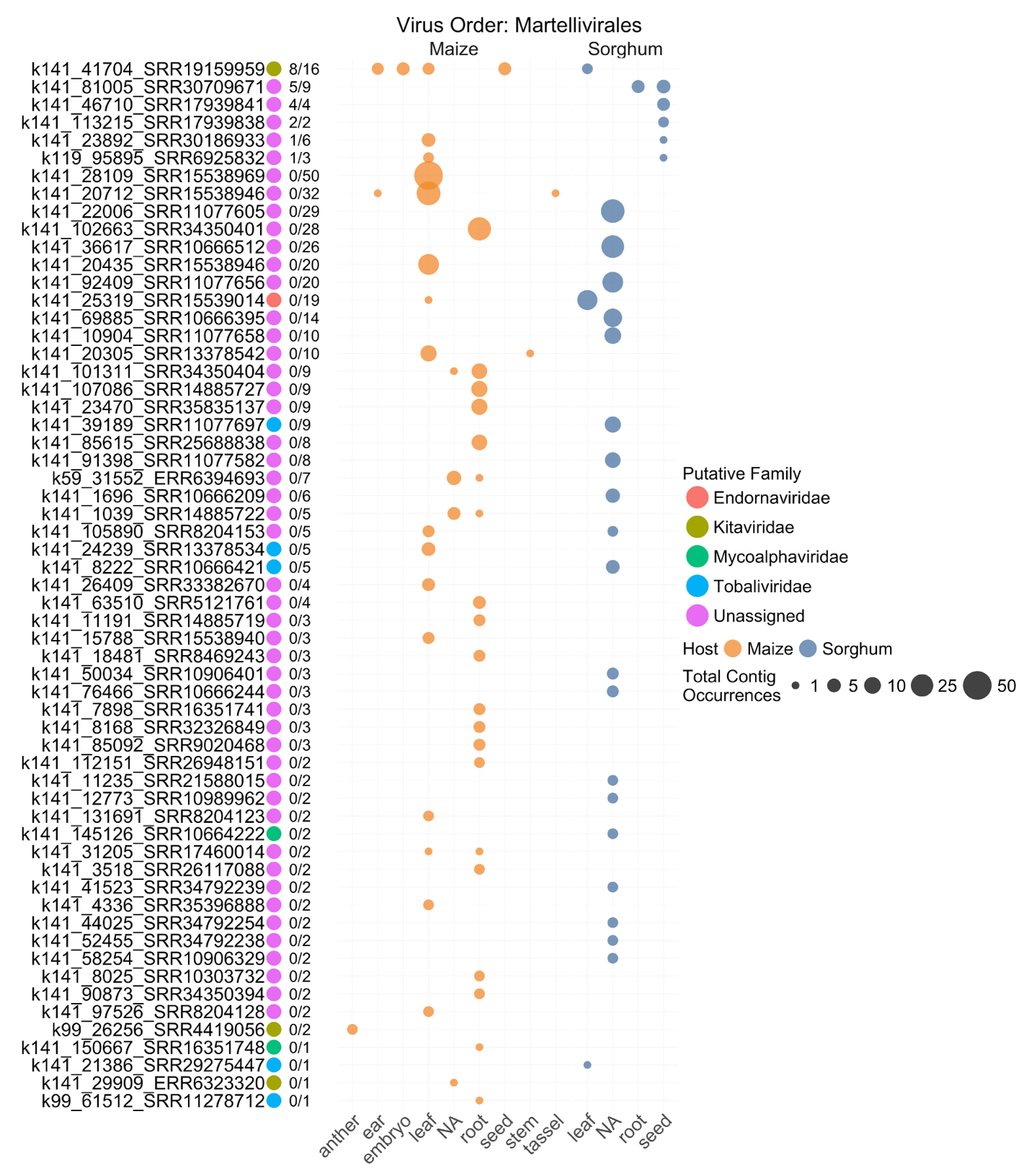

Figure S12. Uncharacterized viral contigs, classified in the *Martellivirales* order based on RdRP palmscan, per host tissue. Viral contigs that were near-complete genomes were grouped into putative families based on phylogeny, and family assignments are shown. Family assignments were not attempted for incomplete viral genomes or fragments. The fraction represents the number of times an uncharacterized viral contig was assembled in target tissues (seed, embryo, SAM) over the total number of times it occurred.

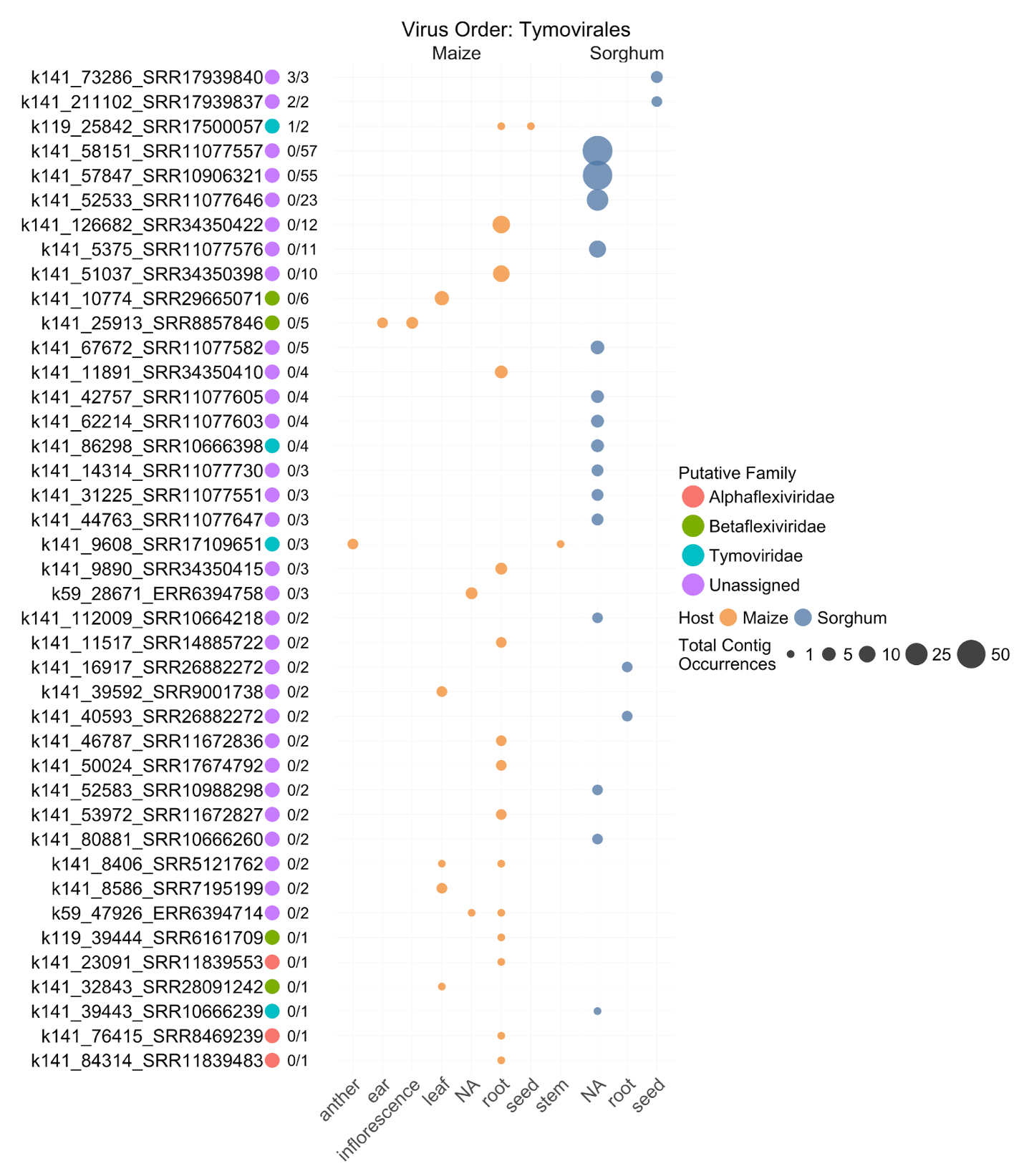

Figure S13. Uncharacterized viral contigs, classified in the *Tymovirales* order based on RdRP palmscan, per host tissue. Viral contigs that were near-complete genomes were grouped into putative families based on phylogeny, and family assignments are shown. Family assignments were not attempted for incomplete viral genomes or fragments. The fraction represents the number of times an uncharacterized viral contig was assembled in target tissues (seed, embryo, SAM) over the total number of times it occurred.

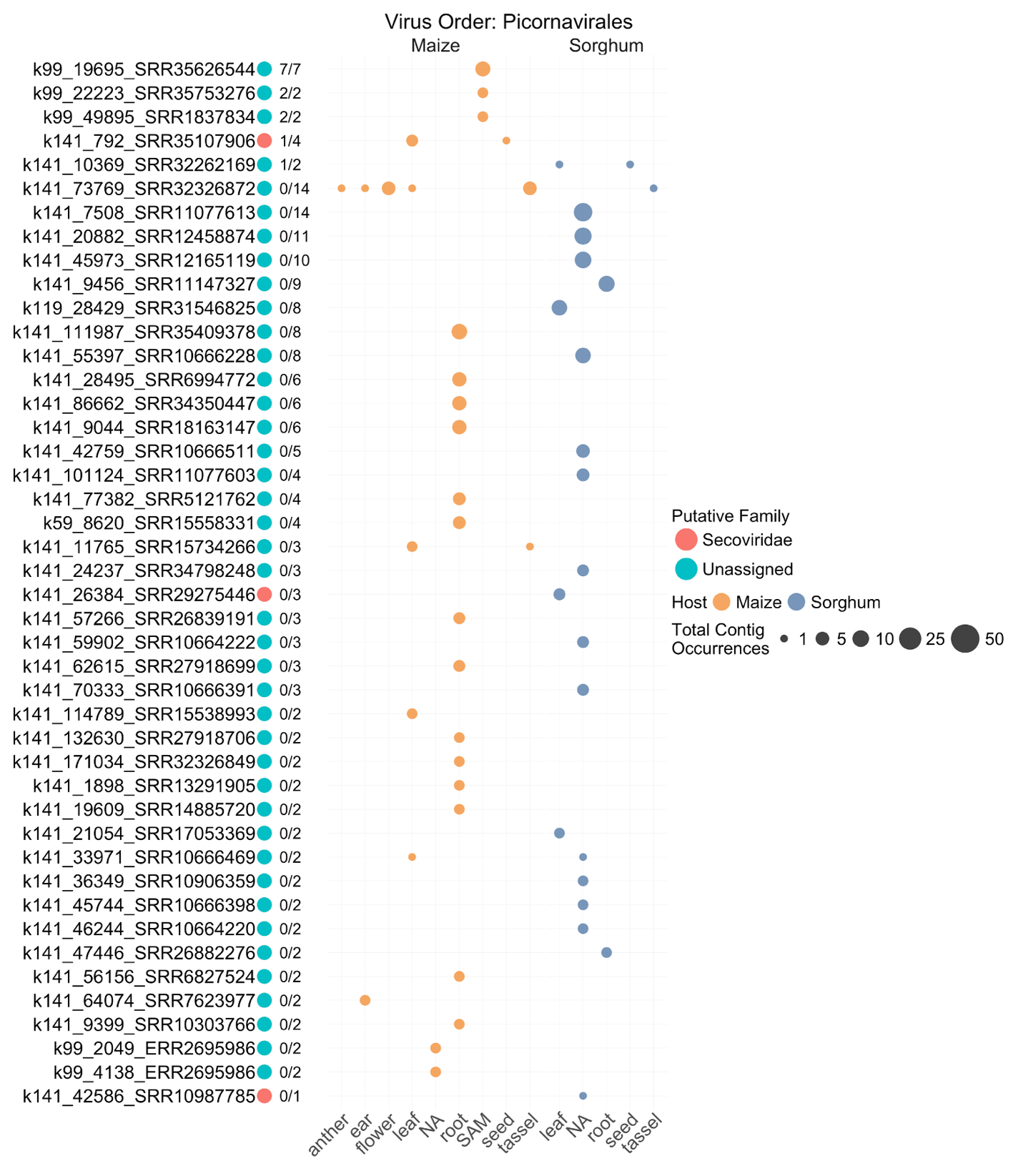

Figure S14. Uncharacterized viral contigs, classified in the *Picornavirales* order based on RdRP palmscan, per host tissue. Viral contigs that were near-complete genomes were grouped into putative families based on phylogeny, and family assignments are shown. Family assignments were not attempted for incomplete viral genomes or fragments. The fraction represents the number of times an uncharacterized viral contig was assembled in target tissues (seed, embryo, SAM) over the total number of times it occurred.

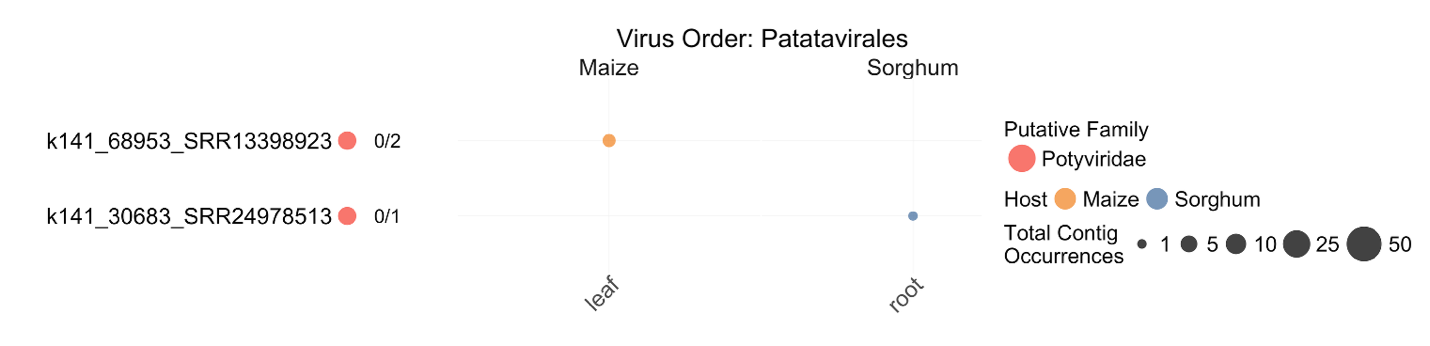

Figure S15. Uncharacterized viral contigs, classified in the *Patatavirales* order based on RdRP palmscan, per host tissue. Viral contigs that were near-complete genomes were grouped into putative families based on phylogeny, and family assignments are shown. Family assignments were not attempted for incomplete viral genomes or fragments. The fraction represents the number of times an uncharacterized viral contig was assembled in target tissues (seed, embryo, SAM) over the total number of times it occurred.

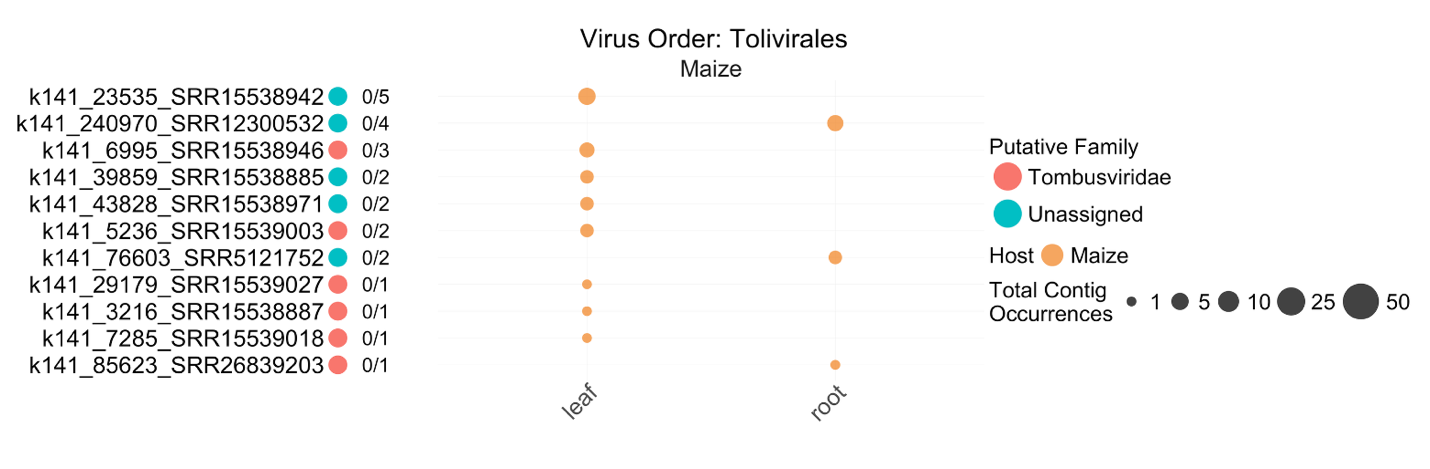

Figure S16. Uncharacterized viral contigs, classified in the *Tolivirales* order based on RdRP palmscan, per host tissue. Viral contigs that were near-complete genomes were grouped into putative families based on phylogeny, and family assignments are shown. Family assignments were not attempted for incomplete viral genomes or fragments. The fraction represents the number of times an uncharacterized viral contig was assembled in target tissues (seed, embryo, SAM) over the total number of times it occurred.

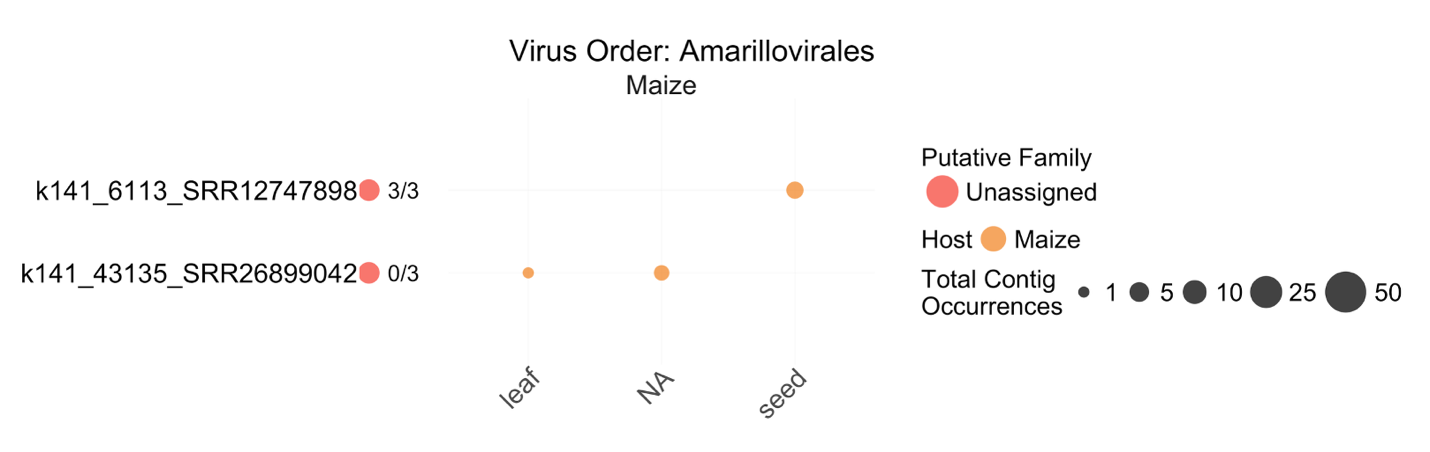

Figure S17. Uncharacterized viral contigs, classified in the *Amarillovirales* order based on RdRP palmscan, per host tissue. Viral contigs that were near-complete genomes were grouped into putative families based on phylogeny, and family assignments are shown. Family assignments were not attempted for incomplete viral genomes or fragments. The fraction represents the number of times an uncharacterized viral contig was assembled in target tissues (seed, embryo, SAM) over the total number of times it occurred.
